# Ether lipids control lysosomal lipid storage through V-ATPase-dependent lipid influx

**DOI:** 10.64898/2026.12.09.771051

**Authors:** Enzhe Khazeeva, Justine Strebel, Claudine Gaudon-Plesse, Mooneecka Seetharaman, Wei Sheng Yap, Marine Kleiber, Kuang-Jing Huang, Valérie Demais, Corinne Wendling, Nario Tomishige, Wolfgang Raffelsberger, Toan Nguyen, Georgiana Forguson, Sidney Steiman, Lujaina Elbakr, Dong-Kyu Kim, Kevin Brown, Steven Erwood, Andrew T. Quaile, William D Gwynne, J Rafael Montenegro-Burke, Johannes Berger, Jacky Goetz, Vincent Hyenne, Jason Moffat, Toshihide Kobayashi, Catherine Tomasetto, Fabien Alpy, Peter K. Kim, Evgueni A. Ivakine, Maxime Boutry

**Affiliations:** Genetics and Genome Biology Program, The Hospital for Sick Children, Toronto, ON M5G 0A4, Canada; Department of Molecular Genetics, University of Toronto, Toronto, ON, Canada; Institut de Génétique et de Biologie Moléculaire et Cellulaire (IGBMC), Illkirch, France; Université de Strasbourg, Strasbourg, France; CNRS, UMR 7104, F-67400 Illkirch, France; Institut National de la Santé et de la Recherche Médicale (INSERM), U 1258, Illkirch, France; Cell and Systems Biology Program, Hospital for Sick Children, Peter Gilgan Centre for Research and Learning, Toronto, Ontario M5G0A4, Canada; Department of Biochemistry, University of Toronto, Toronto, ON, Canada; INSERM UMR_S1109, University of Strasbourg, Strasbourg, France; Plateforme Imagerie In Vitro, CNRS UPS-3156, NeuroPôle, Strasbourg, France; Université de Strasbourg, INSERM, UMS 38, Imaging Core Facility PIC-STRA, CRBS, Strasbourg, France; Laboratoire de Bioimagerie et Pathologies, UMR 7021 CNRS, Faculté de Pharmacie, Université de Strasbourg, F67401 Illkirch, France; Department of Physiology, University of Toronto, Toronto, ON M5S 1A8, Canada; Terrence Donnelly Centre for Cellular and Biomolecular Research, University of Toronto, Toronto, ON, Canada; Department of Pathobiology of the Nervous System, Center for Brain Research, Medical University of Vienna, Vienna, 1090, Austria; CNRS, SNC5055, Strasbourg, France; Cellular Informatics Laboratory, RIKEN PRI, Wako, 351-0198 Saitama, Japan

**Author notes:** Corresponding authors: Evgueni A. Ivakine Peter Gilgan Centre for Research & Learning The Hospital for Sick Children 686 Bay Street, 19-9800 Toronto, Ontario M5G0A4, Canada Maxime Boutry IGBMC 1 rue Laurent Fries 67400 Illkirch, France. These authors contributed equally to this work (Enzhe Khazeeva, Justine Strebel).

## Abstract

In many lysosomal storage diseases (LSDs), lipids accumulate within lysosomes and disrupt cellular homeostasis, and strategies to reduce these toxic accumulations are urgently required. Using a genome-wide CRISPR knockout screen in Niemann-Pick disease type C (NPC) cells, we identified the ether lipid synthesis pathway as a regulator of lysosomal cholesterol storage. Genetic or pharmacological inhibition of ether lipid synthesis reduced cholesterol storage in NPC cells and patient fibroblasts, and sphingomyelin, globotriaosylceramide and GM2 storage in models of Niemann-Pick disease type A (NPA), Fabry and Tay-Sachs diseases, respectively. Mechanistic studies showed that ether lipid-deficient cells displayed increased lysosomal pH, caused by reduced abundance and activity of the lysosomal V-ATPase, establishing ether lipids as key regulators of lysosomal acidification. Surprisingly, partial inhibition of the V-ATPase was itself sufficient to reduce lysosomal lipid storage in NPC, NPA, Fabry and Tay-Sachs models. In NPC cells, this reflected a restricted influx of cholesterol, rather than enhanced clearance, due to decreased LDL uptake and blunted formation of intraluminal vesicles destined for lysosomal degradation. Our work thus identifies ether lipids as regulators of the lysosomal V-ATPase, with potential implications for peroxisomal disorders, and establishes inhibition of ether lipid synthesis and partial inhibition of the V-ATPase as candidate strategies to limit lipid accumulation in LSDs.

## Introduction

Lysosomes are key degradative organelles characterized by an acidic luminal pH of ∼4.5 that is established by the lysosomal vacuolar H^+^ ATPase (V-ATPase), a multi-subunit complex that pumps protons into the lysosomal lumen^1^. This acidic pH favors the activity of lysosomal hydrolases, which mediate the breakdown of macromolecules, such as proteins and lipids, delivered to lysosomes^1^. Thus, lysosomes play key roles in the acquisition of nutrients and in the recycling of damaged cellular components and are major cellular hubs for lipid catabolism and trafficking.

Lysosomal storage diseases (LSDs) are a group of over 50 rare clinically heterogeneous inherited diseases characterized by the accumulation of materials in late endosomes/lysosomes (hereafter referred to as lysosomes)^2^. Many LSDs are caused by mutations impairing the function of a lysosomal hydrolase or a transporter, leading to the toxic accumulation of undigested or trapped lipids in lysosomes^2,3^. For instance, Niemann-Pick disease type C (NPC) is caused by loss-of-function mutations in genes encoding the lysosomal cholesterol transporters NPC1 and NPC2, leading to the striking accumulation of free cholesterol in lysosomes^4,5^. As in several LSDs, this primary storage is accompanied by the secondary accumulation of other lipids, such as sphingomyelin and gangliosides^6,7^. LSD symptoms range from neurodegeneration to hepatosplenomegaly depending on the nature of the accumulating material and the organ in which it accumulates. Most LSDs are fatal and therapeutic solutions are urgently needed^2^. At the cellular level, strategies are therefore required to lower the lysosomal lipid burden in LSDs. Several studies have investigated how to promote the egress of accumulated lipids from lysosomes and shown that forcing physical contact between lysosomes and the endoplasmic reticulum (ER) or promoting lysosomal exocytosis, which releases lysosome luminal content to the extracellular space, reduces lysosomal cholesterol storage in NPC cells^8,9^. Another possibility to reduce lipid storage in LSD cells is to limit the influx of the accumulating lipid into lysosomes. This is the basis of substrate reduction therapy, in which the synthesis of the accumulating lipid is inhibited to prevent its storage. For instance, miglustat-mediated inhibition of ganglioside synthesis reduces lysosomal ganglioside accumulation in cellular models of NPC and Tay-Sachs disease^10,11^. This suggests that modulating the cellular mechanisms controlling the delivery of lipids to lysosomes could represent a strategy to reduce toxic lipid storage in LSDs. One of the major contributors to lipid influx to lysosomes is the endocytic system^12^, in particular through the endocytosis of lipoproteins such as LDL (low-density lipoprotein)^13^ and via the elimination of intraluminal vesicles (ILVs), formed in endo-lysosomes, by lysosomal hydrolases^14^.

Here, using a CRISPR KO screen performed on NPC cells as a model for LSDs, we identified the ether lipid synthesis pathway as a new potential target to reduce lysosomal lipid accumulations in LSD cells. Ether lipids are a poorly characterized class of peroxisome-derived phospholipids, whose cellular functions remain largely elusive^15,16^. Inhibition of ether lipid synthesis led to a significant decrease in lysosomal lipid burden in four different LSD cell models, including patient fibroblasts from three distinct LSDs. Our mechanistic studies showed that this reductive effect was due to a key new function of ether lipids in the regulation of lysosomal pH by the V-ATPase. Thus, ether lipid deficiency lowers lysosomal V-ATPase activity, and this limits the influx of lipids to lysosomes through reduced LDL uptake and decreased formation of ILVs in endo-lysosomes. We confirmed the mechanism by showing that direct partial inhibition of the V-ATPase is itself sufficient to reduce lysosomal lipid accumulations across four different LSD cell models. Altogether, our work establishes inhibition of ether lipid synthesis and direct partial inhibition of the V-ATPase as new candidate strategies to limit the lysosomal accumulation of lipids in LSDs.

## Results

### A CRISPR KO screen identifies the ether lipid synthesis pathway as a regulator of lysosomal cholesterol storage in NPC cells

Using NPC cells, we performed a CRISPR KO screen to identify pathways that could be targeted to reduce lysosomal lipid accumulations in LSDs. We used HEK293T cells bearing NPC1^I1061T^, one of the most common mutations in patients^17^, which show the typical lysosomal cholesterol accumulation, revealed by filipin and by the recombinant cholesterol probe GFP-D4H^18^ staining in organelles positive for the lysosome marker LAMP1 (**Sup Fig 1A and B**). We based our screen on LysoTracker (a dye accumulating in acidic lysosomes) fluorescence intensity, which is strikingly increased in NPC cells as a consequence of the increased number and volume of lysosomes driven by cholesterol storage (**Fig 1A**). Cells were transduced with a lentiviral genome-wide CRISPR KO library, then stained and sorted by LysoTracker fluorescence. sgRNAs were then sequenced from cells sorted for low LysoTracker fluorescence (Low) and compared with unsorted cells (**Fig 1B**). Strikingly, the top hits — those whose KO most strongly reduced the LysoTracker phenotype — were enriched in genes encoding peroxisomal proteins (**Fig 1C, Supplementary data 1**) including every protein required for the peroxisomal step of ether lipid synthesis (**Fig 1D**). Ether lipids are phospholipids characterized by an ether or vinyl-ether bond at the *sn*-1 position. They make up almost 20% of all membrane lipids, yet their cellular functions remain largely elusive^15,16^. Their synthesis starts in peroxisomes and is completed in the ER where the ether bond can be converted to a vinyl-ether bond to generate plasmalogens (**Fig 1D**)^15^. Our screen therefore suggests that targeting ether lipid synthesis could be a novel strategy to reduce lysosomal lipid accumulation in LSD cells.

**Figure 1:**
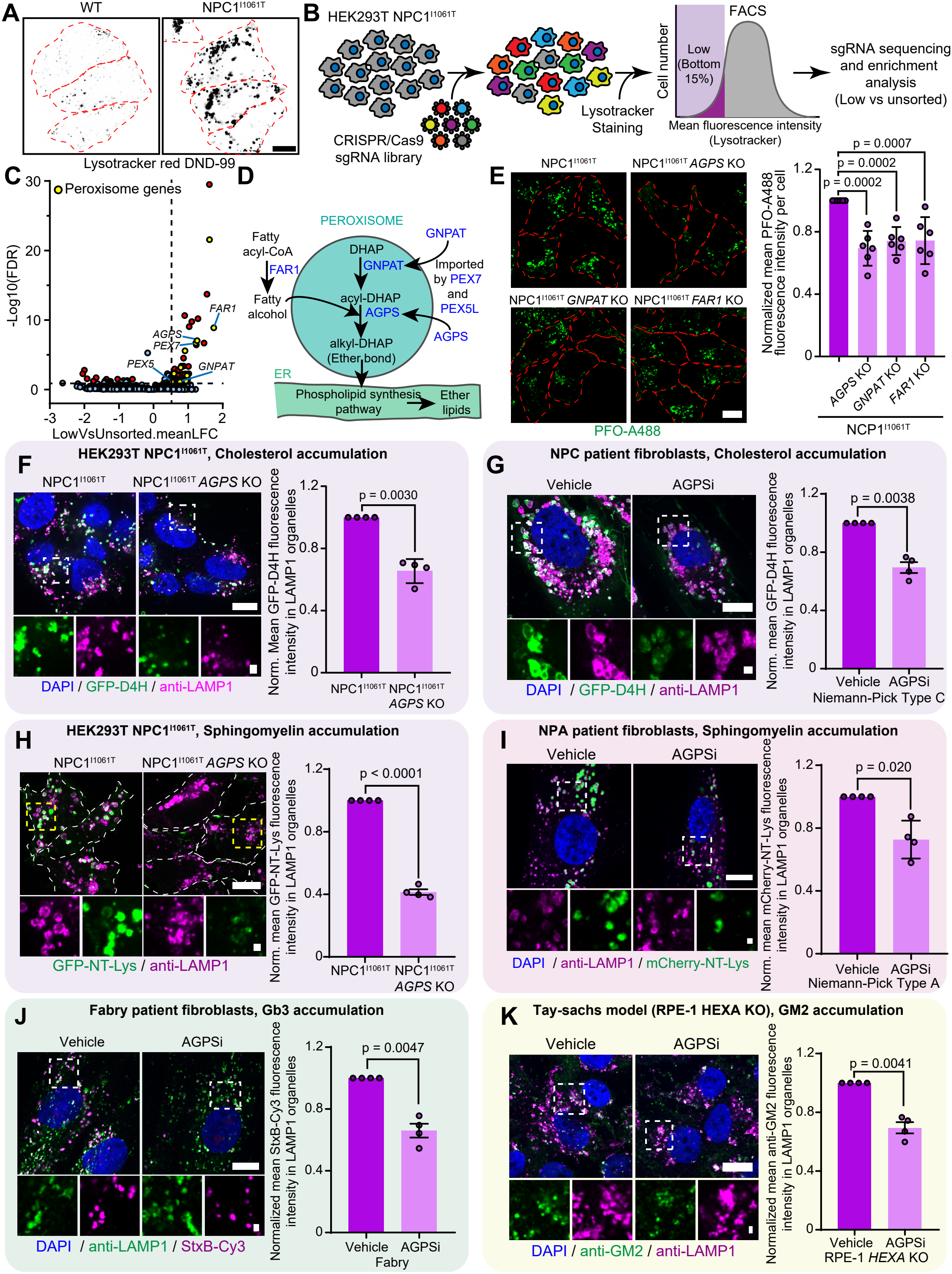
A CRISPR screen identifies ether lipid synthesis as a target whose loss reduces lysosomal lipid storage across four lysosomal storage diseases. **A** WT and NPC1^I1061T^ HEK293T cells stained with LysoTracker red DND-99. **B** Cartoon representation of the CRISPR KO screen strategy used to identify genes for which the KO leads to reduced LysoTracker fluorescence intensity in NPC1^I1061T^ cells. **C** Volcano plot of genes from low LysoTracker fluorescence intensity sorted cells vs unsorted cells. Hits are shown in red and peroxisome genes in yellow. **D** Ether lipid synthesis pathway. The five proteins required for this pathway are shown in blue. **E** HEK293T NPC1^I1061T^, NPC1^I1061T^ *AGPS* KO, NPC1^I1061T^ *GNPAT* KO and NPC1^I1061T^ *FAR1* KO cells stained with the cholesterol probe PFO-A488 and quantification of the normalized mean PFO-A488 fluorescence intensity per cell. Cells are outlined in red. **F** Lysosomal cholesterol staining in NPC1^I1061T^ and NPC1^I1061T^ *AGPS* KO cells and quantification of the normalized mean GFP-D4H fluorescence intensity in LAMP1-positive organelles. **G** Lysosomal cholesterol staining in vehicle and AGPSi-treated (100 µM, 4 days) NPC patient-derived fibroblasts and quantification of the normalized mean GFP-D4H fluorescence intensity in LAMP1-positive organelles. **H** Lysosomal sphingomyelin staining in NPC1^I1061T^ and NPC1^I1061T^ *AGPS* KO cells and quantification of the normalized mean GFP-NT-Lys fluorescence intensity in LAMP1-positive organelles. **I** Lysosomal sphingomyelin staining in vehicle and AGPSi-treated (100 µM, 4 days) NPA patient-derived fibroblasts. **J** Lysosomal Gb3 staining in vehicle and AGPSi-treated (100 µM, 4 days) Fabry patient-derived fibroblasts. **K** Lysosomal GM2 staining in vehicle and AGPSi-treated (100 µM, 4 days) *HEXA* KO RPE-1 cells. **A**, **E**-**K** Images are representative of at least three independent experiments. Scale bars: 10 µm and 1 µm (insets). **E**-**K** Each data point represents the mean of one independent experiment; bars show mean ± SEM. At least 12 cells per condition analyzed in each experiment. **E** one-way ANOVA with Holm-Sidak’s multiple comparisons test; **F–K** two-sided paired t-test.

To further characterize the role of ether lipids in NPC cells, we individually deleted three genes essential for their synthesis (*AGPS*, *GNPAT*, or *FAR1)* in WT and NPC1^I1061T^ HEK293T cells (**Sup Fig 1C**). Lipidomics analysis performed on whole-cell lysates confirmed the ether lipid deficiency in *AGPS* KO and NPC1^I1061T^ *AGPS* KO cells (**Sup Fig 1D, Supplementary data 2**). Consistent with the screen, ether lipid-deficient NPC1^I1061T^ cells had strongly reduced LysoTracker fluorescence intensity (**Sup Fig 1E**). We used the cholesterol probe PFO-A488 (fluorescently labelled perfringolysin O) to confirm that this reduction reflected lower cholesterol storage. We found significantly reduced intracellular staining with PFO-A488, indicating that abolishing ether lipid synthesis alleviates cholesterol storage in NPC cells (**Fig 1E**). This reduction reflected a decrease in lysosomal cholesterol, as the fluorescence intensity of GFP-D4H was significantly reduced in LAMP1-positive organelles in NPC1^I1061T^ *AGPS* KO cells (**Fig 1F**). In addition, inhibiting ether lipid synthesis using the AGPS inhibitor AGPSi (AGPS-IN-1^19^, 100 µM, 4 days) significantly lowered lysosomal cholesterol storage in skin fibroblasts from an I1061T-homozygous NPC patient^20^ (**Fig 1G**), phenocopying the genetic ablation of *AGPS* in HEK293T NPC1^I1061T^ cells.

We then used a pharmacological approach to show that ether lipids themselves regulate cholesterol storage in NPC cells. We supplemented cells with batyl alcohol (BA, 20 µM, 4 days), an ether lipid precursor that bypasses the peroxisomal step in the synthesis pathway (**Sup Fig 2A**) and therefore restores ether lipid synthesis in ether lipid-deficient cells^21^. In NPC1^I1061T^ *AGPS* KO cells, BA restored LysoTracker and PFO-A488 fluorescence to that of NPC1^I1061T^ cells, confirming that the observed phenotype is attributable to ether lipid deficiency (**Sup Fig 2B and C**). Conversely, forcing ether lipid synthesis through BA supplementation strikingly aggravated cholesterol storage in NPC1^I1061T^ cells (**Sup Fig 2D**). Collectively, our results show that ether lipids regulate lysosomal cholesterol accumulation in NPC cells.

**Figure 2:**
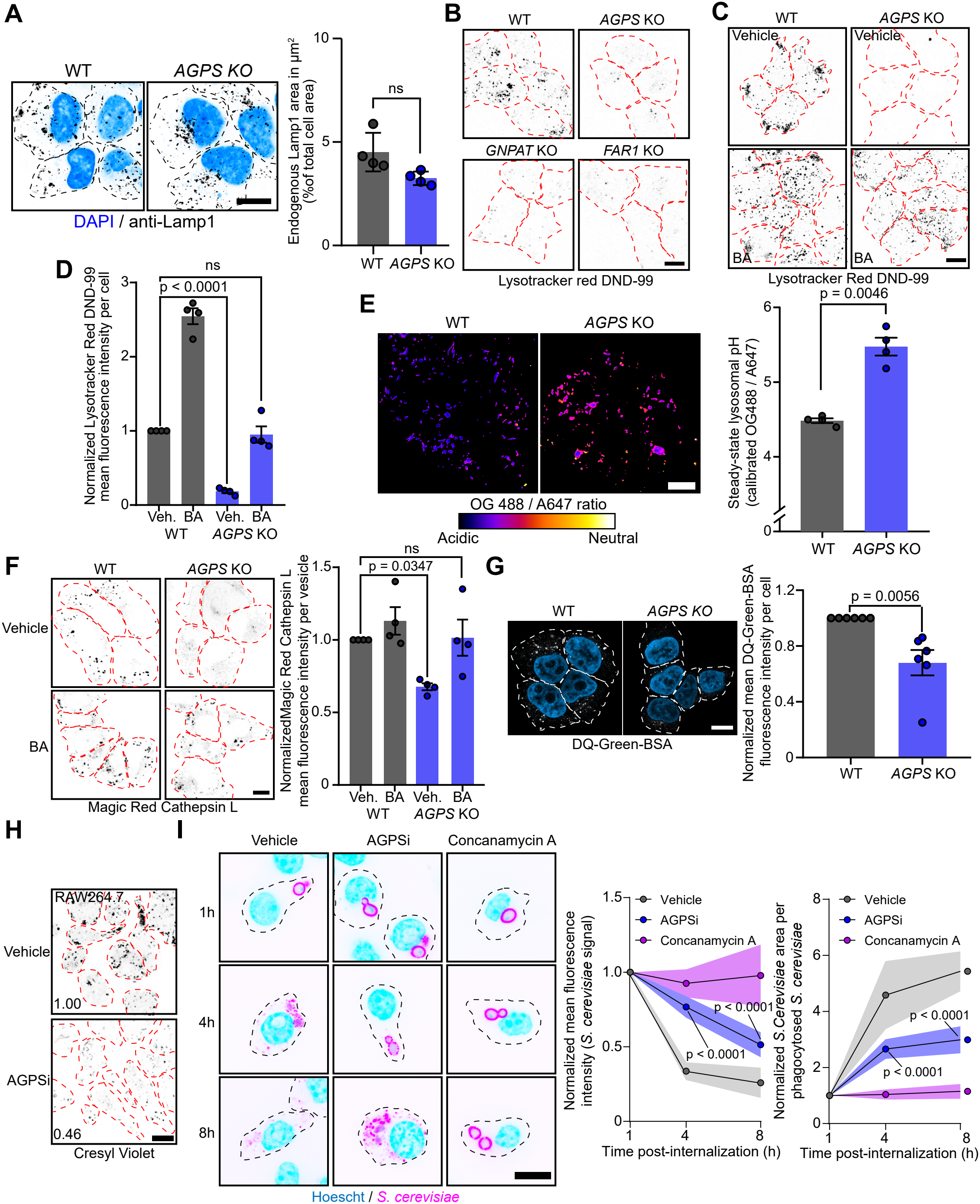
Ether lipid deficiency leads to increased lysosomal pH. **A** WT and AGPS KO cells stained for lysosomes using an anti-LAMP1 antibody. Cells are outlined in black. Quantification of the percentage of total cell area occupied by LAMP1-positive structures. **B** Live HEK293T WT, *AGPS* KO, *GNPAT* KO and *FAR1* KO cells stained with LysoTracker red DND-99. **C** Live HEK293T WT and *AGPS* KO cells treated with BA (20 µM, 4 days) or with vehicle control and stained with LysoTracker red DND-99. **D** Quantification of the normalized LysoTracker mean fluorescence intensity per cell. **E** Lysosomal pH was quantified using a ratiometric method using two dextrans labelled with pH-sensitive Oregon Green 488 and pH-insensitive A647, respectively. Ratios of mean fluorescence intensity of OG488 / A647 are shown in pseudocolor. Quantification of lysosomal pH value after calibration. **F** WT and *AGPS* KO HEK293T cells treated with vehicle or BA (20 µM, 4 days) and incubated with Magic Red cathepsin L substrate. Quantification of the normalized Magic Red cathepsin L mean fluorescence intensity per vesicle. **G** DQ Green BSA assay in WT and *AGPS* KO cells. Cells are outlined in white. Quantification of the normalized mean DQ Green BSA fluorescence intensity per cell. **H** Live RAW264.7 macrophages treated with vehicle control or with AGPSi (100 µM, 4 days) and stained with cresyl violet. **I** RAW264.7 macrophages treated with vehicle control, AGPSi (100 µM, 4 days) or concanamycin A (added 1 h after phagocytosis, 500 nM) phagocytosing opsonized *S. cerevisiae*. Quantification of the normalized mean fluorescence intensity and area of opsonized *S. cerevisiae* staining. **A-C**, **E**-**I** Images are representative of at least three independent experiments. Scale bars: 10 µm. **A, D**-**G, I** Each data point represents the mean of one independent experiment; bars show mean ± SEM, with **A** 9 to 18 cells, **D** 7 to 28 cells, **E** 6 to 12 cells, **F** three different fields containing at least 5 cells, **G** 10 to 29 cells, **I** 6 to 11 phagosomes per condition analyzed in each experiment. **A, E, G** Two-sided paired t-test. **D, F, I** Two-way ANOVA, Dunnett’s multiple comparisons test.

### Inhibition of ether lipid synthesis reduces lysosomal lipid storage across multiple LSDs

Having identified ether lipids as key regulators of lysosomal cholesterol accumulation in NPC cells, we next tested whether blocking ether lipid synthesis also reduces the accumulation of other storage lipids and extends to additional LSD models. In NPC, the lysosomal accumulations of cholesterol are accompanied by secondary accumulations of other lipids, such as sphingomyelin^6^, which can be stained using the recombinant sphingomyelin probe NT-Lys^22^ (**Sup Fig 3A**). We found that NPC1^I1061T^ *AGPS* KO cells had decreased lysosomal sphingomyelin storage compared with NPC1^I1061T^ cells (**Fig 1H**). We then extended this to three additional LSD models: patient fibroblasts from Niemann-Pick disease type A (NPA) and Fabry disease, and an RPE-1 cell model of Tay-Sachs disease (**Sup Fig 3B**). In NPA, loss-of-function mutations in *SMPD1*, which encodes lysosomal acid sphingomyelinase^22^, cause striking lysosomal sphingomyelin accumulation (**Sup Fig 3C**) that was reduced by AGPSi (100 µM, 4 days) treatment (**Fig 1I**). In Fabry disease, loss-of-function mutations in *GLA* cause lysosomal accumulation of globotriaosylceramide (Gb3)^2^, which can be detected by fluorescently labelled recombinant domain B of Shiga toxin (StxB^23^) (**Sup Fig 3D**). AGPSi (100 µM, 4 days) treatment significantly reduced Gb3 accumulation in lysosomes in Fabry disease patient fibroblasts (**Fig 1J**). Finally, we generated RPE-1 cells knocked out for *HEXA* as a cellular model for Tay-Sachs disease, which is characterized by the lysosomal accumulation of the ganglioside GM2^2^. Loss of HEXA activity was confirmed using an enzymatic assay (**Sup Fig 3E**) and was accompanied by robust lysosomal GM2 storage (**Sup Fig 3F**) that was strongly decreased by AGPSi (100 µM, 4 days) treatment (**Fig 1K**). Collectively, our results show that inhibition of ether lipid synthesis reduces lysosomal storage of four distinct lipid species across four LSD cell models, including patient-derived skin fibroblasts, establishing ether lipids as regulators of lysosomal lipid accumulation in LSDs.

**Figure 3:**
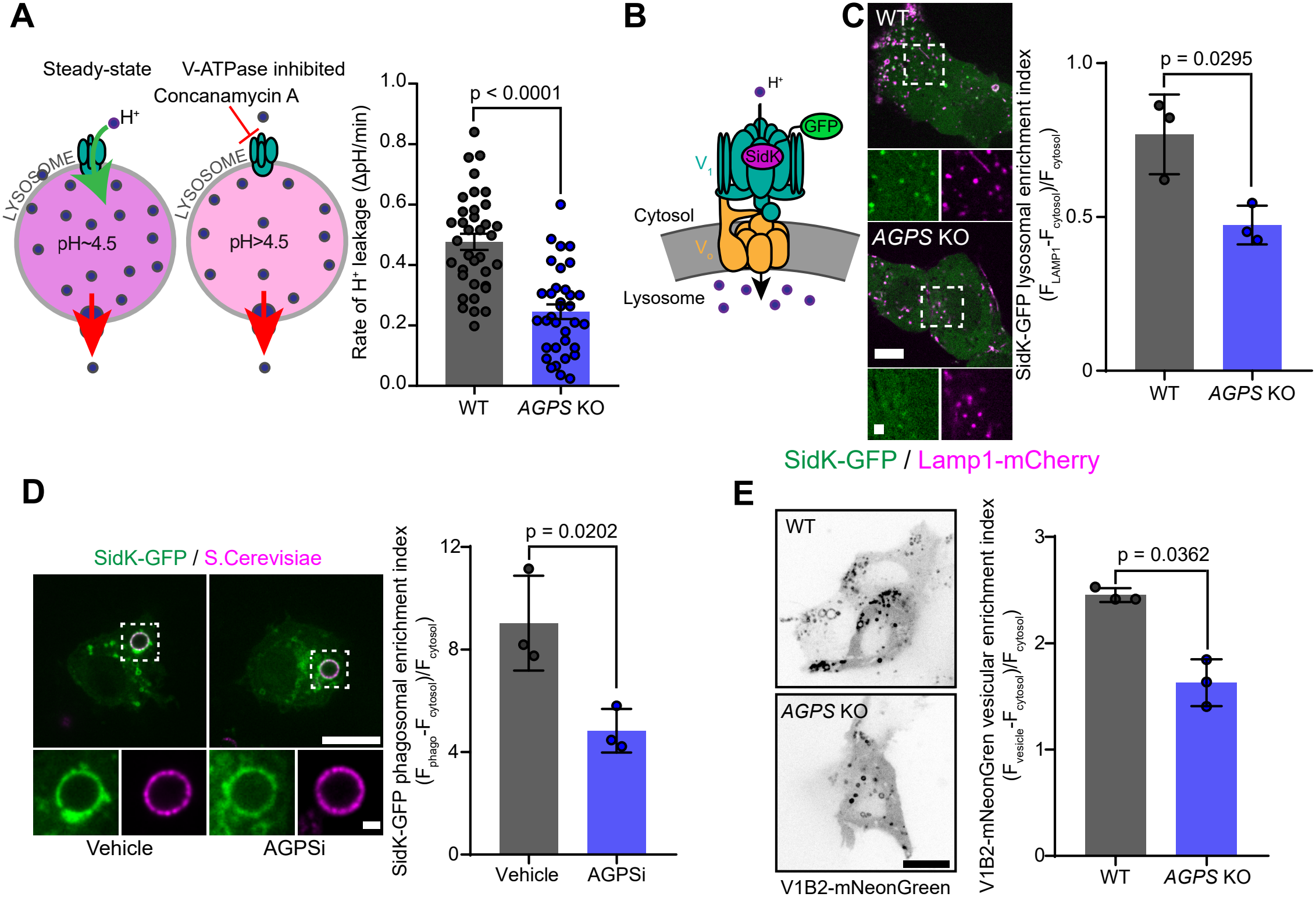
Ether lipid deficiency reduces V-ATPase abundance and activity at lysosomes. **A** Lysosomal pH was measured immediately after inhibition of the V-ATPase using concanamycin A (500 nM) using the ratiometric dextran method (**Fig 2E)** to evaluate the V-ATPase activity by measuring the rate of lysosomal pH increase per min (ΔpH/min), assuming that protons imported by the V-ATPase were equivalent to the efflux of protons from lysosomes at steady state. The graph shows the mean ± SEM with at least 34 cells from 4 independent experiments. Unpaired t-test. **B** Cartoon representation of SidK-GFP binding to the V-ATPase. **C** WT and *AGPS* KO HEK293T cells overexpressing LAMP1-mCherry and SidK-GFP. The enrichment of SidK-GFP at LAMP1-positive organelles ((F_LAMP1_-F_cytosol_)/F_cytosol_) was calculated to compare the abundance of lysosomal V-ATPase between cells. **D** RAW264.7 macrophages phagocytosing opsonized *S. cerevisiae* and overexpressing SidK-GFP. The enrichment of SidK-GFP at phagosomes ((F_phago_-F_cytosol_)/F_cytosol_) was calculated to compare the abundance of lysosomal V-ATPase between the cells. **E** WT and *AGPS* KO HEK293T cells overexpressing V_1_B2-mNeonGreen. The vesicular enrichment of V_1_B2-mNeonGreen ((F_vesicle_-F_cytosol_)/F_cytosol_) was calculated to compare the abundance of lysosomal V-ATPase between cells. **C**-**E** Images are representative of at least three independent experiments. Scale bars: 10 µm and 1 µm (insets). **C**-**E** Each data point represents the mean of one independent experiment; bars show mean ± SEM, with **C** 13 to 23 cells, **D** 6 to 15 phagosomes, **E** 10 to 13 cells per condition analyzed in each experiment. **C-E** Two-sided paired t-test.

### Ether lipids are key regulators of lysosomal pH

To understand how ether lipid deficiency reduces lysosomal lipid storage in LSD cells, we first sought to determine the role of ether lipids in lysosomal biology in a physiological context. LAMP1 immunostaining revealed no obvious morphological changes and showed that LAMP1 area normalized to that of total cell area was similar in WT and *AGPS* KO HEK293T cells (**Fig 2A**). Next, we used LysoTracker to stain for acidic lysosomes and observed that its fluorescence was strikingly lower in ether lipid-deficient cells (**Fig 2B**). This phenotype was due to the loss of ether lipids, as supplementing the cells with BA rescued LysoTracker fluorescence in *AGPS* KO cells to that of vehicle-treated WT cells (**Fig 2C and D**).

We reasoned that the loss of LysoTracker fluorescence, which is a coarse indicator of lysosomal pH, could result from an altered acidification of lysosomes. We therefore measured lysosomal pH ratiometrically, using endocytosed dextrans^24^ conjugated to pH-sensitive Oregon Green-488 (OG488) and pH-insensitive Alexa Fluor 647 (A647). The ratio of the fluorescence intensity of OG488 over A647 in cells was measured and converted into pH values after calibration^25^. This showed that the lysosomal pH was approximately 1 pH unit higher in *AGPS* KO cells than in WT cells (**Fig 2E**), indicating that ether lipid deficiency impairs lysosomal acidification.

Because most lysosomal hydrolases require an acidic pH^26,27^, we reasoned that the increased lysosomal pH in ether lipid-deficient cells should alter lysosomal catabolism. Consistently, the pH-dependent activity of cathepsin L^24^, assessed using a fluorogenic assay (Magic Red Cathepsin L), was decreased in *AGPS* KO cells and restored to WT levels by BA supplementation (**Fig 2F**). *AGPS* KO cells also showed significantly reduced fluorescence from DQ Green BSA, a self-quenched endocytosed substrate whose degradation in lysosomes generates fluorescent products^28^, compared with WT cells (**Fig 2G**). Finally, we tested the importance of ether lipids for lysosomal catabolism by following the degradation of a more complex cargo: IgG-opsonized *S. cerevisiae* phagocytosed by RAW264.7 macrophages. We chose *S. cerevisiae* as phagocytic prey because yeasts lack ether lipids^29^, and therefore their breakdown in phagosomes does not supply the cells with exogenous ether lipids. We first observed that in RAW264.7 cells, AGPSi treatment (100 µM, 4 days) markedly reduced the fluorescence intensity of cresyl violet (**Fig 2H**), a coarse indicator of lysosomal pH^30^, showing that in these cells too, inhibition of ether lipid synthesis increases lysosomal pH. Then, we monitored *S. cerevisiae* degradation by quantifying intracellular IgG using a fluorescently labelled secondary antibody. Vehicle-treated cells showed a progressive degradation of the IgG-opsonized *S. cerevisiae* after 4 h of internalization, and this was more pronounced at 8 h as shown by the strong decrease in opsonin fluorescence (**Fig 2I**). Degradation was accompanied by the formation of opsonin-positive vesicles, a process known as phagosome resolution^31^. The V-ATPase inhibitor concanamycin A, which blocks lysosomal acidification and thus cargo degradation, served as a negative control. Interestingly, AGPSi-treated cells showed a strong delay in degradation (**Fig 2I**), confirming that ether lipid deficiency impairs the catabolic activity of lysosomes. Collectively, our results show that ether lipid deficiency alkalinizes lysosomes, thereby inhibiting the activity of lysosomal hydrolases, identifying ether lipids as new regulators of lysosomal acidification and degradation.

### Ether lipid deficiency lowers lysosomal V-ATPase activity by reducing its abundance

We hypothesized that ether lipids may regulate lysosomal pH through a V-ATPase-dependent mechanism. Thus, we tested whether ether lipid deficiency lowers lysosomal V-ATPase activity by monitoring the rate of pH increase in WT and *AGPS* KO cells immediately after chemical inhibition of the V-ATPase (**Fig 3A**). This assay provides an indirect measure of V-ATPase activity because at steady state, proton efflux is assumed to be exactly counterbalanced by V-ATPase-mediated influx of protons^25^. The rate of pH increase was decreased in *AGPS* KO cells (**Fig 3A**), indicating that ether lipid deficiency partially reduces the activity of the lysosomal V-ATPase, thereby impairing lysosomal acidification. We therefore asked why the V-ATPase activity was blunted. As lysosomal acidity correlates with V-ATPase abundance at the lysosomal membrane^25^, we quantified lysosomal V-ATPases by live imaging using the *Legionella pneumophila* effector protein SidK that specifically binds to the V_1_A subunit of the V-ATPase^25^ (**Fig 3B**). In contrast to WT cells, where SidK-GFP was readily found on Lamp1-mCherry organelles, the enrichment of SidK-GFP on lysosomes was significantly reduced in *AGPS* KO cells (**Fig 3C**). We also measured V-ATPases on phagolysosomes, large lysosome-related structures highly enriched in V-ATPases^25^. In AGPSi-treated macrophages expressing SidK-GFP, phagolysosomes containing opsonized *S. cerevisiae,* which were imaged once lysosomal fusion with phagosomes was evident (**Sup Fig 4A and B**), showed a significantly decreased enrichment of SidK-GFP (**Fig 3D**). Finally, enrichment of the V-ATPase subunit V_1_B2-mNeonGreen^32^ at vesicles was decreased in *AGPS* KO cells compared with WT cells (**Fig 3E**), consistent with decreased V-ATPase abundance at lysosomes. Conversely, we asked whether promoting ether lipid synthesis would increase the abundance of V-ATPase at lysosomes. BA-treated WT and NPC1^I1061T^ cells had increased enrichment of SidK-GFP at lysosomes (**Sup Fig 4C and D**). Collectively, our results indicate that ether lipid deficiency leads to a reduced amount of V-ATPases at lysosomes, explaining their increased pH.

**Figure 4:**
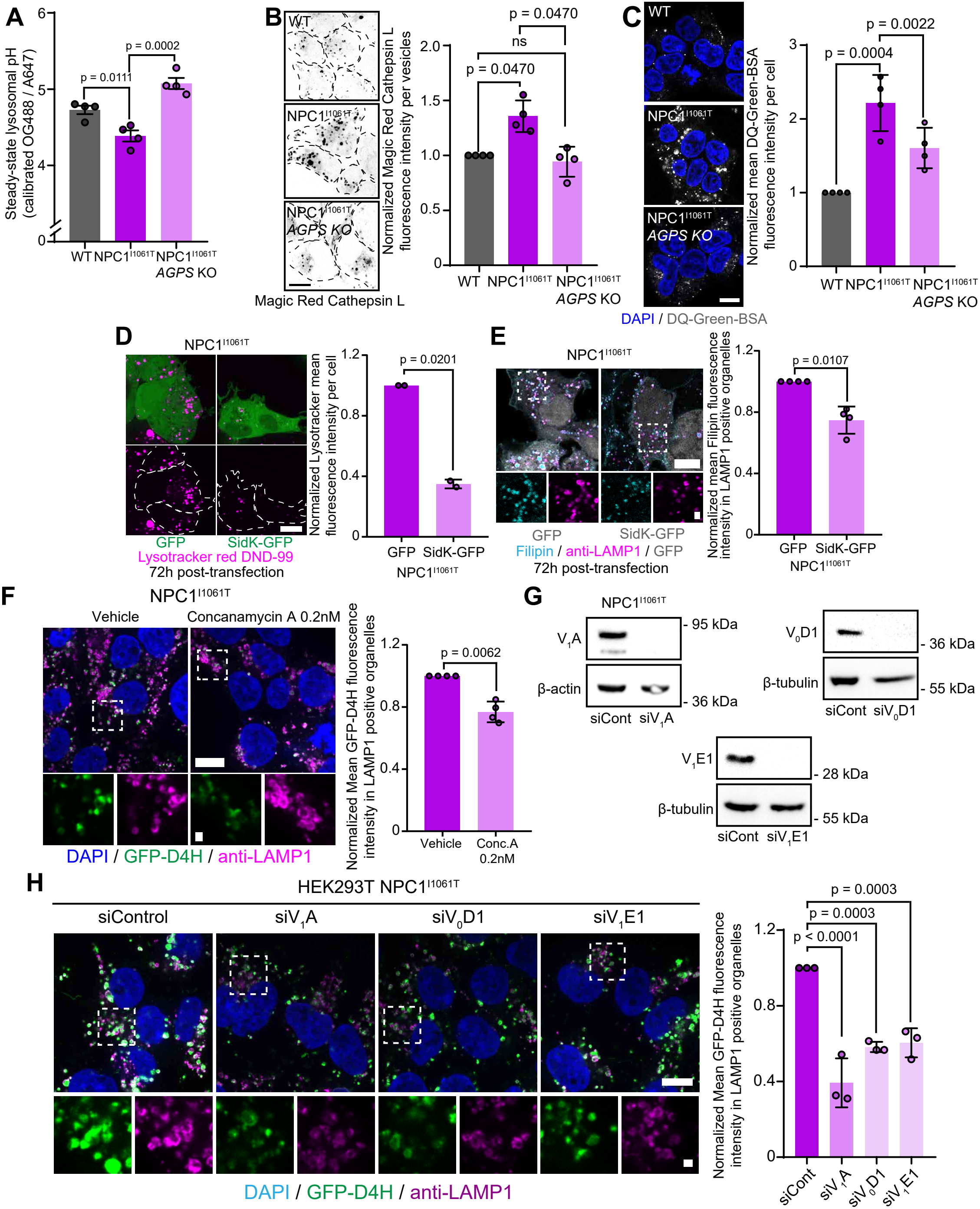
Partially reducing V-ATPase activity lowers lysosomal cholesterol accumulation in NPC cells. **A** Quantification of lysosomal pH value after calibration from WT, NPC1^I1061T^ and NPC1^I1061T^ *AGPS* KO cells, using Oregon Green 488 dextran and Alexa 647 dextran. **B** WT, NPC1^I1061T^ and NPC1^I1061T^ *AGPS* KO cells incubated with Magic Red cathepsin L. Cells are outlined in black. Quantification of normalized Magic Red cathepsin L mean fluorescence intensity per vesicle. **C** WT, NPC1^I1061T^ and NPC1^I1061T^ *AGPS* KO cells incubated with DQ Green BSA for 5 h. Quantification of the normalized mean DQ Green BSA fluorescence intensity per cell. **D** NPC1^I1061T^ HEK293T cells overexpressing the V-ATPase inhibitor SidK-GFP or GFP and stained with LysoTracker red DND99. Quantification of the normalized mean LysoTracker red DND-99 fluorescence intensity per cell. **E** NPC1^I1061T^ HEK293T cells overexpressing the V-ATPase inhibitor SidK-GFP or GFP and stained with filipin and anti-LAMP1. Quantification of the normalized mean filipin fluorescence intensity per cell and in LAMP1-positive organelles. **F** NPC1^I1061T^ HEK293T cells treated with concanamycin A (0.2 nM, 48 h) and stained with GFP-D4H and anti-LAMP1. Quantification of the normalized mean GFP-D4H fluorescence intensity in LAMP1-positive organelles. **G** Western blots performed 72 h post-transfection in NPC1^I1061T^ HEK293T cells treated with the indicated siRNA. β-actin was used as a loading control. **H** NPC1^I1061T^ HEK293T cells treated with the indicated siRNA and stained with GFP-D4H and anti-LAMP1, 72 h after siRNA transfection. Quantification of the normalized mean GFP-D4H fluorescence intensity within LAMP1-positive organelles. **B**-**H** Images are representative of two (**D**) or at least three (**B-C**, **E-H**) independent experiments. Scale bars: 10 µm and 1 µm (insets). **A**-**F, H** Each data point represents the mean of one independent experiment; bars show mean ± SEM, with **A** 15 to 20 cells, **B** 4 to 6 different fields containing at least 5 cells, **C** 11 to 29 cells**, D** 9 to 22 cells, **E** 14 to 20 cells, **F** 14 to 20 cells, **H** 15 to 20 cells per condition analyzed in each experiment. **A-C, H** One-way ANOVA with Holm-Sidak’s multiple comparisons test. **D-F** Two-sided paired t-test.

### Ether lipid deficiency reverses multiple lysosomal and mitochondrial alterations in NPC cells

We then monitored steady-state lysosomal pH in WT, NPC1^I1061T^ and NPC1^I1061T^ *AGPS* KO cells and found that NPC1^I1061T^ cells had slightly hyper-acidified lysosomes (**Fig 4A**) compared with WT cells. Remarkably, ether lipid deficiency increased lysosomal pH in NPC1^I1061T^ cells, raising it above that of WT cells and eliminating the hyper-acidification phenotype. Consistent with this hyper-acidification phenotype, NPC1^I1061T^ cells showed increased Magic Red Cathepsin L and DQ Green BSA fluorescence intensity compared with WT cells, whereas both were reduced in NPC1^I1061T^ *AGPS* KO cells (**Fig 4B and C**). Together, these results show that ether lipid deficiency increases lysosomal pH and partially corrects the altered lysosomal degradative activity observed in NPC1^I1061T^ cells.

In addition, mitochondrial alterations are well documented in NPC cells^33–35^. Thus, we asked whether ether lipid deficiency would improve mitochondrial health in NPC cells. To test this, we assessed the morphology of the mitochondrial network and evaluated mitochondrial membrane potential using TMRM (25 nM, 1 h). We found that NPC cells displayed a fragmented mitochondrial network and an increased TMRM signal (∼20%) compared with WT cells (**Sup Fig 5A and B**). Both alterations were reversed in NPC1^I1061T^ *AGPS* KO cells: mitochondrial morphology was comparable to that of WT cells, while the TMRM signal fell approximately 6% below WT levels. Together, our data suggest that reducing lysosomal cholesterol storage through ether lipid deficiency improves mitochondrial health in NPC cells.

**Figure 5:**
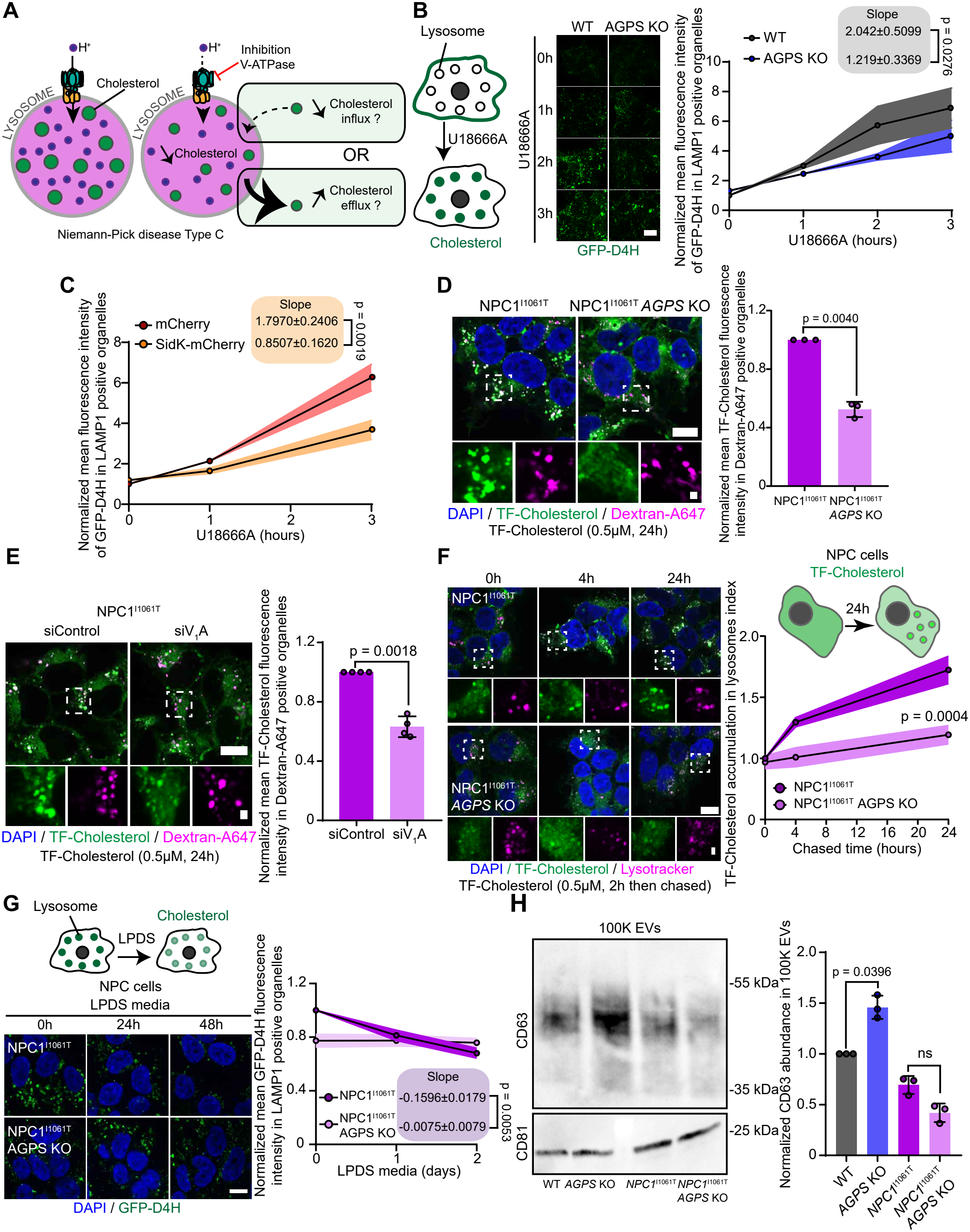
Reduced V-ATPase activity limits cholesterol influx to NPC lysosomes. **A** Lysosomal cholesterol storage reduction in NPC cells upon V-ATPase partial inhibition can be explained by a reduced influx of cholesterol to lysosomes and/or an increased cholesterol efflux. **B-C** Cholesterol influx to lysosomes was monitored by quantifying the accumulation of cholesterol in lysosomes of (**B**) WT and *AGPS* KO cells and of (**C**) WT cells overexpressing mCherry or the V-ATPase inhibitor SidK-mCherry upon NPC1 inhibition using U18666A (2 µg/mL). GFP-D4H and anti-LAMP1 (not shown) were used to detect cholesterol and lysosomes, respectively. **D-E** Representative images of (**D**) NPC1^I1061T^ and NPC1^I1061T^ *AGPS* KO HEK293T cells and of (**E**) NPC1^I1061T^ cells treated with the indicated siRNAs and cultured with TF-Cholesterol (0.5 µM, 24 h) and pulse-chased with dextran-A647 to mark lysosomes. The normalized TF-Cholesterol fluorescence intensity in dextran-A647 positive organelles was quantified. **F** Cholesterol influx from the plasma-membrane and intracellular membranes to lysosomes was monitored by quantifying the rate of accumulation of TF-Cholesterol in lysosomes (dextran-A647) in NPC1^I1061T^ and NPC1^I1061T^ *AGPS* KO HEK293T cells. Cells were incubated with TF-Cholesterol (0.5 µM) and chased for the indicated times. **G** Cholesterol efflux from lysosomes in NPC1^I1061T^ and NPC1^I1061T^ *AGPS* KO HEK293T cells was quantified by monitoring the reduction of lysosomal cholesterol over time after culturing cells in LPDS media. GFP-D4H and anti-LAMP1 (not shown) were used to detect cholesterol and lysosomes, respectively. **H** EVs were isolated from conditioned media from indicated cells by ultracentrifugation. CD63 and CD81 (control EV marker) abundance in EVs was monitored by western blot. ns = not significant. **B-H** Data are representative of at least three independent experiments. Scale bars: 10 µm and 1 µm (insets). **B**-**H** Each data point represents the mean of one independent experiment; bars show mean ± SEM, with **B** 10 to 20 cells, **C** 10 to 18 cells, **D** 18 to 19 cells, **E** 12 to 16 cells, **F** 11 to 25 cells, **G** 19 to 36 cells per condition analyzed in each experiment. **D-E** Two-sided paired t-test. **B, C, F, G** Two-way ANOVA, Dunnett’s multiple comparisons test. **H** One-way ANOVA with Holm-Sidak’s multiple comparisons test.

### Directly reducing V-ATPase activity is sufficient to lower lysosomal cholesterol storage in NPC cells

We next asked whether the reduction in lysosomal cholesterol caused by ether lipid deficiency could be explained by reduced V-ATPase activity. To test this, we directly inhibited the lysosomal V-ATPase in NPC1^I1061T^ cells by expressing the V-ATPase protein inhibitor SidK^25^, which led to a marked reduction in LysoTracker signal, confirming V-ATPase inhibition (**Fig 4D**). Interestingly, this was linked to a reduction in lysosomal cholesterol storage in NPC1^I1061T^ cells (**Fig 4E and Sup Fig 6A**). We next investigated whether V-ATPase inhibition could also reduce cholesterol accumulation in cells lacking NPC1. To this end, we used NPC1^-/-^ mouse embryonic fibroblasts (MEFs)^36^, which display massive intracellular cholesterol accumulations (**Sup Fig 6B**). SidK-mCherry expression in these cells led to a significant reduction in intracellular cholesterol staining with GFP-D4H, compared with mCherry alone (**Sup Fig 6C**), indicating that this effect is not specific to the NPC1^I1061T^ mutation and cannot be explained by a rescue of the misfolded NPC1^I1061T^ protein.

**Figure 6:**
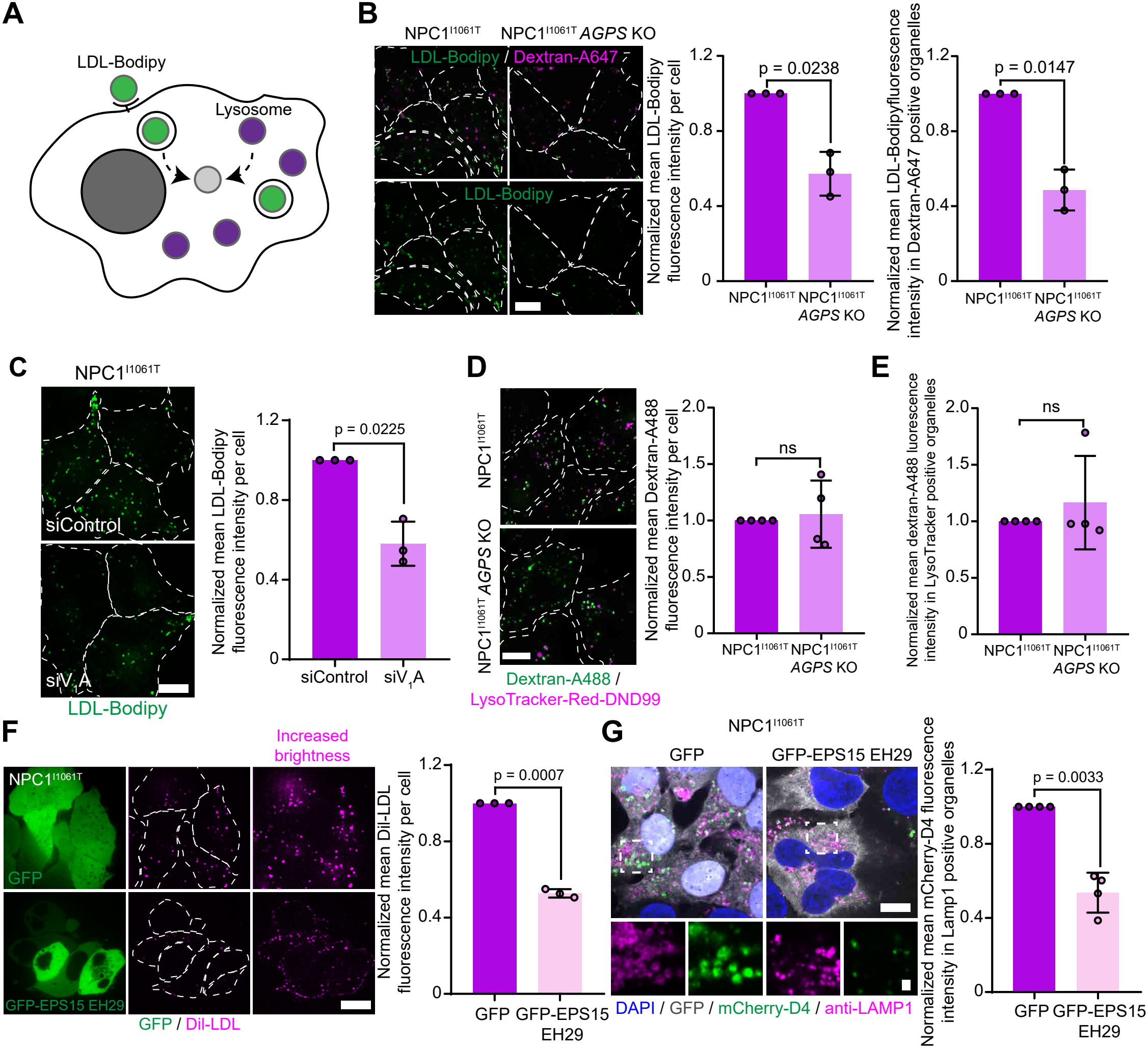
Ether lipid deficiency or V-ATPase subunit depletion selectively reduces LDL uptake in NPC cells. **A-C** LDL endocytosis was monitored using LDL-Bodipy and overnight-chased dextran-A647 (lysosomes). Cells were incubated with 25 µg/mL LDL-Bodipy for 1 h in LPDS media. Cells are outlined in white. The graphs show the quantification of the normalized mean LDL-Bodipy fluorescence intensity per cell and in dextran-A647 positive organelles. (**A**) Cartoon representation of the experiment. (**B**) NPC1^I1061T^ and NPC1^I1061T^ *AGPS* KO HEK293T cells. (**C**) NPC1^I1061T^ HEK293T cells treated with the indicated siRNAs. **D-E** NPC1^I1061T^ and NPC1^I1061T^ *AGPS* KO HEK293T cells cultured with dextran-A488 for 4 h in regular media. Lysosomes were stained with LysoTracker Red DND-99. Cells are outlined in white. Quantification of the normalized mean dextran-A488 fluorescence intensity per cell (**D**) and in LysoTracker-positive organelles (**E**). ns = not significant. **F-G** NPC1^I1061T^ HEK293T cells overexpressing GFP or the dominant-negative EPS15 construct GFP-EPS15-EH29. (**F**) Cells were incubated with DiI-LDL (25 µg/mL for 1 h) in LPDS media. Cells are outlined in white. Quantification of the normalized mean DiI-LDL fluorescence intensity per cell. (**G**) Cells were fixed 48 h after transfection and cholesterol and lysosomes were stained using mCherry-D4 and anti-LAMP1, respectively. Quantification of the normalized mean mCherry-D4 fluorescence intensity in LAMP1-positive organelles. **B-D**, **F**-**G** Images are representative of at least three independent experiments. Scale bars: 10 µm and 1 µm (insets). **B-G** Each data point represents the mean of one independent experiment; bars show mean ± SEM, with **B** 24 to 25 cells, **C** 15 to 25 cells, **D**-**E** 20 to 25 cells, **F** 12 to 18 cells, **G** 12 to 19 cells per condition analyzed in each experiment. **B-G** Two-sided paired t-test.

To further show the direct involvement of the V-ATPase, we partially inhibited the V-ATPase using sub-nanomolar concentrations of concanamycin A^37^, which caused no visible toxicity, and found that this decreased lysosomal cholesterol storage in NPC cells (**Fig 4F**). Finally, we depleted individual V_1_A, V_0_D1 or V_1_E1 subunits by siRNA to reduce V-ATPase activity in NPC1^I1061T^ cells (**Fig 4G and Sup Fig 6D**). Each depletion robustly decreased cresyl violet signal, consistent with lowered V-ATPase activity (**Sup Fig 6E**), and significantly reduced lysosomal cholesterol storage (**Fig 4H**). Taken together, our results demonstrate that partial inhibition of the lysosomal V-ATPase, achieved by three independent means, is sufficient to markedly reduce lysosomal cholesterol accumulation in NPC cells, supporting a model in which ether lipid deficiency reduces lysosomal cholesterol storage by lowering V-ATPase activity. This is unexpected, as V-ATPase inhibition is known to cause accumulation of undigested material, including lipids, in lysosomes^38–40^. Thus, our findings raise an important mechanistic question: does the partial inhibition of the V-ATPase reduce lysosomal cholesterol in NPC cells by limiting cholesterol delivery to lysosomes, or by promoting its clearance from lysosomes?

### Reduced V-ATPase activity limits cholesterol influx to NPC lysosomes

We therefore asked whether the reduced cholesterol storage seen in NPC1-mutant cells in which V-ATPase activity is lowered by the loss of ether lipids resulted from decreased cholesterol influx, increased cholesterol efflux, or both (**Fig 5A**).

To assess cholesterol influx, we measured the accumulation of cholesterol in lysosomes in WT and *AGPS* KO cells after acute NPC1 inhibition using U18666A^41^. The rate of cholesterol accumulation in lysosomes, which was approximately linear over 3 h, was significantly reduced in ether lipid-deficient cells (**Fig 5B**). V-ATPase inhibition upon SidK-mCherry expression similarly reduced the rate of cholesterol accumulation in WT U18666A-treated cells (**Fig 5C**). We next sought to independently track cholesterol delivery to lysosomes. We monitored the accumulation of TopFluor-Cholesterol (TF-Cholesterol), a fluorescent analog that is incorporated into the plasma membrane before accumulating in NPC lysosomes^42^, in dextran-labelled lysosomes. After 24 h of incubation, lysosomal TF-Cholesterol was reduced in both NPC1^I1061T^ *AGPS* KO cells and NPC1^I1061T^ cells depleted of V_1_A compared to their respective controls (**Fig 5D and E**). We next pulsed cells with TF-Cholesterol for 2 h and chased it in regular medium to follow its lysosomal accumulation over time. Immediately after the incubation period, TF-Cholesterol was found in the membranes of cells without any obvious storage in lysosomes. NPC1^I1061T^ cells then showed a progressive accumulation in lysosomes that was obvious after 24 h, indicating that TF-Cholesterol was delivered to lysosomes from other membranes. This accumulation was strongly reduced in NPC1^I1061T^ *AGPS* KO cells (**Fig 5F**). Together, these approaches support a model in which reduced cholesterol influx is the mechanism responsible for the decreased lysosomal cholesterol storage observed in NPC cells following disruption of ether lipid synthesis or direct V-ATPase inhibition.

We then asked whether reduced cholesterol storage also involves enhanced cholesterol efflux from NPC lysosomes. To assess cholesterol efflux, we followed lysosomal cholesterol reduction in NPC1^I1061T^ and NPC1^I1061T^ *AGPS* KO cells that were cultured in LPDS (Lipoprotein Deficient Serum) medium, which lacks LDL, a major source of exogenous cholesterol. Over 48 h, NPC1^I1061T^ cells showed a ∼16% reduction per day in GFP-D4H intensity in LAMP1-positive organelles, whereas NPC1^I1061T^ *AGPS* KO cells showed no reduction (**Fig 5G**). Thus, although the lower initial cholesterol load in NPC1^I1061T^ *AGPS* KO cells may limit quantitative comparison, this indicates that lysosomal cholesterol efflux is not increased in NPC1^I1061T^ *AGPS* KO cells.

Lysosomal exocytosis drives lysosomal lipid efflux by releasing lysosomal luminal content into the extracellular space. As this process was recently shown to be promoted in ether lipid-deficient cells^43^, we examined it directly. The amount of CD63-positive exosomes, which represent intraluminal vesicles (ILVs) secreted by the exocytosis of lysosomes^43^, was indeed increased in isolated EVs collected from conditioned media^44^ of ether lipid-deficient cells compared to WT cells (**Fig 5H**). However, there was no increase in CD63 levels in the purified EVs fraction of NPC1^I1061T^ *AGPS* KO compared with NPC1^I1061T^ cells (**Fig 5H**). We next quantified exocytosis events by total internal reflection fluorescence microscopy using a CD63-pHluorin construct^45^ and found no difference between NPC1^I1061T^ and NPC1^I1061T^ *AGPS* KO cells (**Sup Fig 7A**). Finally, mature cathepsin D, released by lysosomal exocytosis^46^, was increased in the conditioned media of *AGPS* KO cells but was similar between NPC1^I1061T^ and NPC1^I1061T^ *AGPS* KO (**Sup Fig 7B**). Thus, although ether lipid deficiency promotes lysosomal exocytosis in WT cells, this effect is lost in NPC cells. Together, these results show that reduced V-ATPase activity lowers lysosomal cholesterol storage by restricting cholesterol delivery to lysosomes rather than by enhancing its efflux.

**Figure 7:**
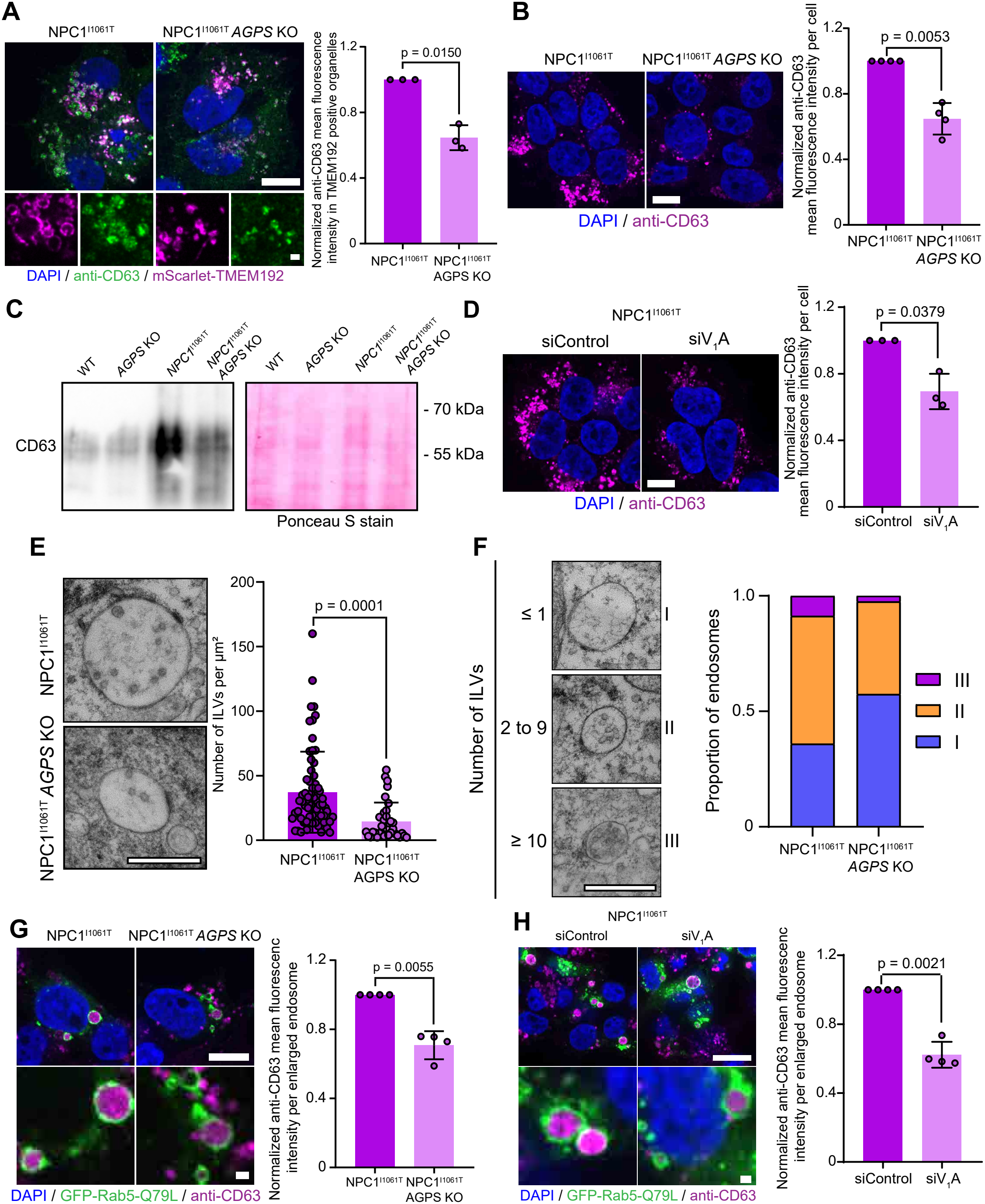
ILV biogenesis is reduced in ether lipid-deficient and V_1_A-depleted NPC cells. **A** NPC1^I1061T^ and NPC1^I1061T^ *AGPS* KO HEK293T cells overexpressing the lysosomal marker mScarlet-TMEM192 and stained for CD63. Quantification of the normalized anti-CD63 mean fluorescence intensity in TMEM192-positive organelles. **B** NPC1^I1061T^ and NPC1^I1061T^ *AGPS* KO HEK293T cells stained for CD63. Quantification of the normalized anti-CD63 fluorescence intensity per cell. **C** Western blot images showing CD63 protein levels in the indicated cells. As the blot was performed in non-reducing conditions, a Ponceau S staining was performed to check equal protein loading between samples. **D** NPC1^I1061T^ HEK293T cells treated with the indicated siRNA and stained for CD63. Cells were PFA-fixed 72 h after siRNA treatment. Quantification of the normalized anti-CD63 fluorescence intensity per cell. **E** ILV-containing endosome in NPC1^I1061T^ and NPC1^I1061T^ *AGPS* KO HEK293T cells. Scale bar: 500 nm. Quantification of the number of ILVs per area per endosome (NPC1^I1061T^ n = 66 endosomes from 5 cells; NPC1^I1061T^ *AGPS* KO n = 34 endosomes from 4 cells). Two-sided unpaired t-test. **F** Endosomes imaged in electron microscopy in NPC1^I1061T^ and NPC1^I1061T^ *AGPS* KO HEK293T cells were classified according to ILV content. **G-H** The formation of ILVs in early endosomes was monitored using overexpression of GFP-Rab5-Q79L to generate enlarged endosomes. Anti-CD63 staining was then used to detect and quantify ILVs in (**G**) NPC1^I1061T^ and NPC1^I1061T^ *AGPS* KO HEK293T cells and in (**H**) NPC1^I1061T^ HEK293T cells treated with the indicated siRNA. Quantification of the normalized anti-CD63 mean fluorescence intensity per enlarged endosome. **A-H** Data are representative of at least three independent experiments. Scale bars: 10 µm and 1 µm (insets). **A-B**, **D**, **G-H** Each data point represents the mean of one independent experiment; bars show mean ± SEM, with **A** 7 to 12 cells, **B** 19 to 25 cells, **D** 15 to 20 cells, G 16 to 43 cells, **H** 18 to 27 cells per condition analyzed in each experiment. **A-B**, **D**, **G-H** Two-sided paired t-test.

### Reduced V-ATPase activity limits cholesterol influx in NPC cells by lowering LDL uptake

Having established that ether lipid deficiency or direct partial inhibition of the V-ATPase reduces lysosomal cholesterol storage by limiting cholesterol influx to NPC lysosomes, we next asked which pathway of lipid delivery to lysosomes is responsible for this reduction. We postulated that this could be due to a reduced lysosomal delivery of LDL, which represents a major source of cholesterol influx for cells^13,47^. To test this, we provided cells with LDL-Bodipy (25 µg/mL, 1 h) and found that its fluorescence was strongly reduced in NPC1^I1061T^ *AGPS* KO and V_1_A-depleted NPC1^I1061T^ cells and lysosomes (**Fig 6A-C**). This indicates that reduced V-ATPase activity blunts LDL uptake in NPC cells. LDL is internalized through clathrin-mediated endocytosis (CME)^13,47^. Thus, to determine whether this phenotype represented a general impairment of endocytosis, we quantified the uptake of dextran, which is internalized by fluid-phase endocytosis. Dextran-A488 fluorescence intensity per cell and in LysoTracker-positive organelles in NPC1^I1061T^ *AGPS* KO and NPC1^I1061T^ cells was similar (**Fig 6D and E**) indicating no global defect in endocytosis. This suggests that altered CME could underlie the decreased LDL uptake in NPC cells upon reduced V-ATPase activity.

We therefore explored this mechanism and inhibited CME by overexpressing GFP-EPS15-EH29, a dominant-negative mutant of the AP-2 adaptor-binding CME component EPS15^48,49^ in NPC1^I1061T^ cells, and quantified lysosomal cholesterol. This drastically reduced the internalization of DiI-LDL that instead accumulated at the plasma membrane (**Fig 6F**), confirming CME inhibition. These cells showed a significant decrease in lysosomal cholesterol storage compared with cells expressing GFP (**Fig 6G**), demonstrating that inhibition of CME reduces lysosomal cholesterol accumulation in NPC cells. Collectively, our results indicate that the reduced V-ATPase activity triggered by ether lipid deficiency limits cholesterol influx to NPC lysosomes by lowering LDL uptake.

### Reduced V-ATPase activity also limits ILV biogenesis, decreasing cholesterol influx from intracellular membranes to NPC lysosomes

Our TF-Cholesterol influx experiments (**Fig 5D-F**) indicate that the influx of intracellular cholesterol to lysosomes was also reduced in ether lipid-deficient or V-ATPase-inhibited NPC cells. As ILV degradation is a major route of intracellular lipid influx to lysosomes and contributes to cholesterol storage in NPC models^14^, we quantified lysosomal ILVs by CD63 staining. We found that NPC1^I1061T^ *AGPS* KO cells showed a reduced amount of CD63 in mScarlet-TMEM192-positive lysosomes compared with NPC1^I1061T^ cells (**Fig 7A**). In addition, we quantified the total cellular levels of CD63 by immunofluorescence and western blot and found that they were reduced in ether lipid-deficient NPC cells (**Fig 7B and C**). Importantly, V_1_A depletion also reduced CD63 levels in NPC cells (**Fig 7D**), consistent with fewer lysosomal ILVs. We next asked whether this reduced amount of lysosomal ILVs was due to decreased biogenesis of ILVs within endosomes. Using transmission electron microscopy, we found that ether lipid-deficient NPC cells had fewer ILVs per endosome and a lower proportion of endosomes containing a moderate (2 to 9) or high number of ILVs (≥ 10), consistent with decreased ILV biogenesis (**Fig 7E-F**). We also monitored ILV biogenesis in endosomes by exploiting the constitutively active Rab5-Q79L mutant, whose overexpression leads to the formation of enlarged endosomes in which ILV content can be assessed by CD63 immunostaining^50^. CD63 levels per enlarged endosome were significantly decreased in ether lipid-deficient NPC cells (**Fig 7G**) and in V_1_A-depleted NPC1^I1061T^ cells (**Fig 7H**), consistent with reduced ILV biogenesis. Collectively, our data support the idea that ether lipid deficiency limits the biogenesis of ILVs and their delivery to lysosomes by lowering V-ATPase activity, a mechanism that results in reduced cholesterol influx to NPC lysosomes.

### Inhibition of ether lipid synthesis or of the V-ATPase lowers lysosomal cholesterol accumulation in NPC1-inhibited human i^3^Neurons

Neurons are particularly sensitive to lysosomal cholesterol accumulation in NPC, which drives neurodegeneration in patients^51^. Having established that loss of ether lipids decreases lysosomal lipid storage through reduced lysosomal V-ATPase activity in NPC cells, we wondered whether impairing ether lipid synthesis or directly inhibiting the V-ATPase would also reduce lysosomal cholesterol storage in neurons. We therefore used i^3^Neurons, cortical-like neurons derived from human induced pluripotent stem cells by induced expression of neurogenin-2^52^, treated with U18666A to induce an NPC phenotype (**Fig 8A**) and quantified lysosomal cholesterol. Lysosomes of AGPSi-treated (100 µM, 4 days) i^3^Neurons had less cholesterol than vehicle-treated control neurons (**Fig 8B**). In addition, we also depleted AGPS in i^3^Neurons equipped with a CRISPR interference system^53^ (**Fig 8C**). Cholesterol storage was reduced in U18666A-treated i^3^Neurons expressing *AGPS*-targeting sgRNAs compared with control neurons expressing a non-targeting control sgRNA (**Fig 8D**). We then inhibited the V-ATPase through SidK-mCherry expression and treated the i^3^Neurons with U18666A. GFP-D4H staining revealed that SidK-mCherry expressing i^3^Neurons showed reduced lysosomal cholesterol accumulation compared with untransfected neurons (**Fig 8E**). Collectively, our data indicate that reduced V-ATPase activity caused by ether lipid deficiency also limits cholesterol accumulation in a pharmacologically induced neuronal model of NPC, consistent with the V-ATPase-dependent mechanism identified in HEK293T cells.

**Figure 8:**
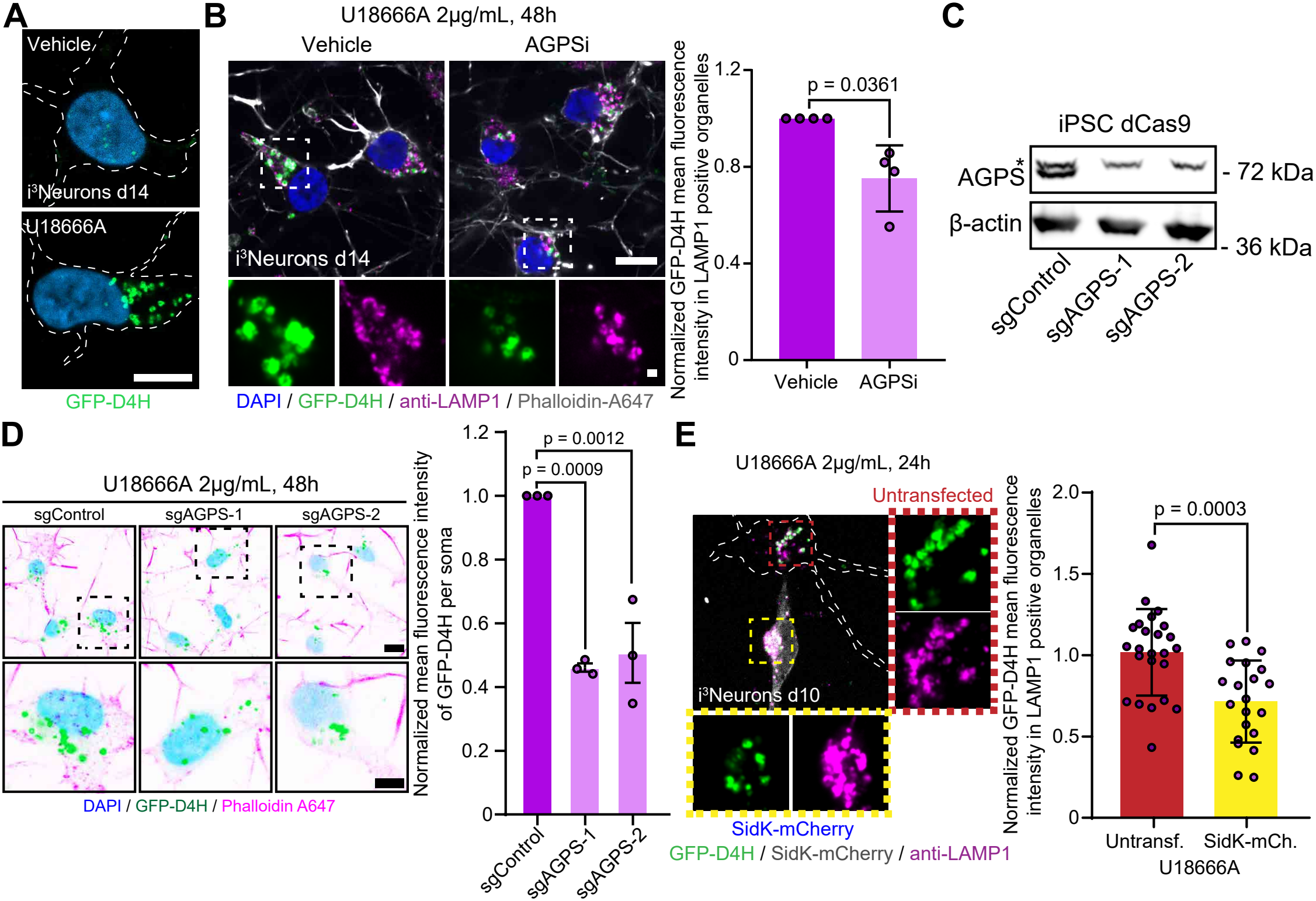
Ether lipid deficiency or direct partial inhibition of the V-ATPase lowers lysosomal cholesterol accumulation in a pharmacologically induced human neuronal model of NPC. **A** i^3^Neurons treated with the NPC1 inhibitor U18666A (2 µg/mL, 48 h) or with vehicle control. Intracellular cholesterol was stained using GFP-D4H. Neurons are outlined in white. **B** i^3^Neurons treated with the NPC1 inhibitor U18666A (2 µg/mL, 48 h) that were also treated with the vehicle control or with the AGPS inhibitor AGPSi (100 µM, 96 h). After PFA fixation, GFP-D4H (cholesterol), anti-LAMP1 (lysosomes) and Phalloidin-A647 (F-Actin) staining were performed. Quantification of the normalized mean GFP-D4H fluorescence intensity in LAMP1-positive organelles. **C** Western blot validation of AGPS depletion on dCas9-KRAB expressing i^3^Neurons that were transduced with lentivirus to express the indicated sgRNA. **D** dCas9-KRAB expressing i^3^Neurons were transduced with lentivirus to express the indicated sgRNA and treated with the NPC1 inhibitor U18666A (2 µg/mL, 48 h) after selection. After PFA fixation, GFP-D4H (cholesterol) and Phalloidin-A647 (F-Actin) staining were performed. Quantification of the normalized mean fluorescence intensity of GFP-D4H per soma. **E** i^3^Neurons overexpressing the V-ATPase inhibitor SidK-mCherry and neighbouring untransfected neurons that were treated with the NPC1 inhibitor U18666A (2 µg/mL, 48 h). After PFA fixation, GFP-D4H (cholesterol) and anti-LAMP1 (lysosomes) staining were performed. Untransfected neurons are outlined in white. Quantification of the normalized GFP-D4H mean fluorescence intensity in LAMP1-positive organelles. n = 26 untransfected cells and 21 SidK-mCherry expressing cells from 3 independent experiments. Two-sided unpaired t-test. **A-E** Data are representative of at least three independent experiments. Scale bars: 10 µm and 1 µm (insets). **B**, **D** Each data point represents the mean of one independent experiment; bars show mean ± SEM, with **B** 10 to 19 cells, **D** 16 to 20 cells per condition analyzed in each experiment. **B**, **E** Two-sided paired t-test, **D** One-way ANOVA with Holm-Sidak’s multiple comparisons test.

### Partial inhibition of the V-ATPase lowers lysosomal lipid accumulations in multiple LSD cell models

As LDL uptake and degradation of ILVs contribute to a global influx of lipids to lysosomes and because inhibiting ether lipid synthesis reduces lysosomal lipid storage in four distinct LSDs (**Fig 1F-K**), we wondered whether a direct partial inhibition of the V-ATPase would lead to the same result. To explore this, we partially inhibited the V-ATPase in NPA, Fabry, and Tay-Sachs models. We found that the expression of the V-ATPase protein inhibitor SidK-GFP^25^ led to a significant reduction in lysosomal sphingomyelin storage in NPA patient fibroblasts (**Fig 9A**). Similarly, V_1_A depletion lowered lysosomal Gb3 storage in Fabry patient fibroblasts (**Fig 9B and C**) and lysosomal GM2 storage in *HEXA* KO RPE-1 cells (**Fig 9D and E**). Further, V_1_A depletion also reduced the secondary lysosomal accumulation of sphingomyelin in NPC cells (**Fig 9F**). Collectively, these results demonstrate that partial inhibition of the V-ATPase is sufficient to reduce lysosomal lipid accumulations in four distinct LSD cell models, supporting the idea that this could be a general strategy to lower lysosomal lipid storage in these diseases.

**Figure 9:**
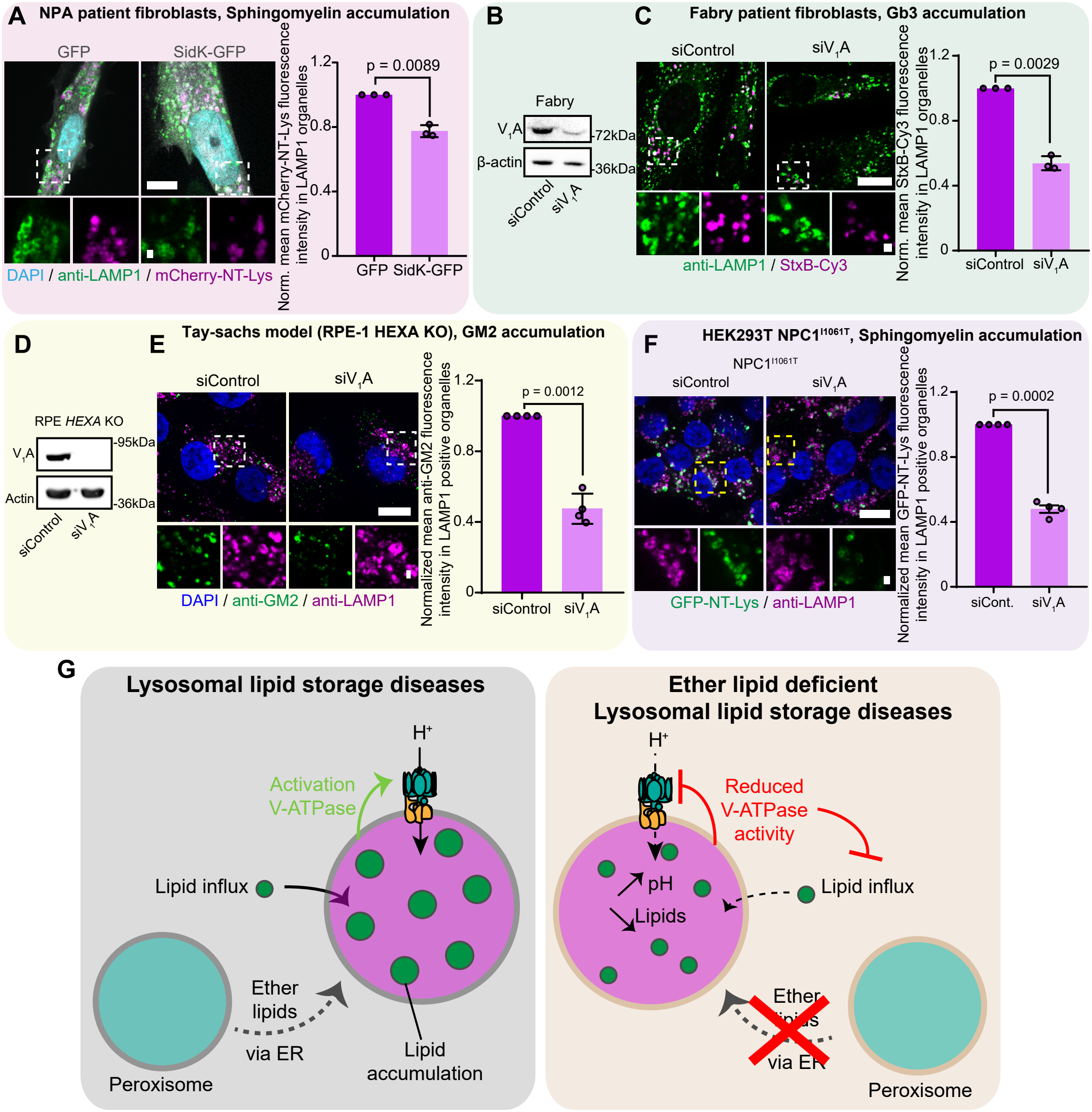
Partial inhibition of the V-ATPase lowers lysosomal lipid storage in LSD cells. **A** NPA human skin fibroblasts overexpressing GFP or the V-ATPase inhibitor (SidK-GFP) were stained for sphingomyelin (mCherry-NT-Lys) and lysosomes (anti-LAMP1). Quantification of the normalized mean mCherry-NT-Lys fluorescence intensity in LAMP1-positive organelles. **B** V_1_A protein level assessed by western blot in Fabry human skin fibroblasts treated with the indicated siRNA. β-actin was used as a loading control. **C** Fabry human skin fibroblasts treated with the indicated siRNA and stained for lysosomes (anti-LAMP1) and Gb3 (StxB-Cy3) after fixation, performed 72 h after siRNA transfection. Quantification of the normalized mean StxB-Cy3 fluorescence intensity in LAMP1-positive organelles. **D** V_1_A protein level assessed by western blot in *HEXA* KO (Tay-Sachs model) RPE-1 cells treated with the indicated siRNA. β-actin was used as a loading control. **E** *HEXA* KO (Tay-Sachs model) RPE-1 cells treated with the indicated siRNA and stained for lysosomes (anti-LAMP1) and GM2 (anti-GM2) after fixation, performed 72 h after siRNA transfection. Quantification of the normalized mean anti-GM2 fluorescence intensity in LAMP1-positive organelles. **F** NPC1^I1061T^ HEK293T cells treated with the indicated siRNA and stained for sphingomyelin (GFP-NT-Lys) and lysosomes (anti-LAMP1). Quantification of the mean GFP-NT-Lys fluorescence intensity in LAMP1-positive organelles. **G** Proposed model: in LSDs, peroxisome-derived ether lipids sustain V-ATPase activity and promote lipid influx to lysosomes, contributing to lysosomal lipid storage. Loss of ether lipids and direct partial inhibition of the V-ATPase limit lipid influx to lysosomes, lowering lysosomal lipid burden in LSD cells. **A-F** Data are representative of at least three independent experiments. Scale bars: 10 µm and 1 µm (insets). **A**, **C, E-F** Each data point represents the mean of one independent experiment; bars show mean ± SEM, with **A** 10 to 20 cells, **C** 15 to 19 cells, **E** 10 to 33 cells, **F** 15 cells per condition analyzed in each experiment. **A**, **C, E-F** Two-sided paired t-test.

## Discussion

A subset of LSDs is characterized by the primary lysosomal accumulation of lipids that disrupts lysosomal function and cellular homeostasis. New actionable targets to lower these accumulations are thus required. Here, using NPC cells as a model, we found that ether lipid deficiency reduces V-ATPase abundance at lysosomes, lowering lysosomal acidification and thereby limiting both LDL uptake and ILV biogenesis, two major routes of cholesterol influx to lysosomes. This restricted cholesterol delivery, rather than enhanced clearance, accounted for the reduced lysosomal cholesterol storage observed in five independent NPC models, including genetic and pharmacological models in human and mouse cells and in human iPSC-derived neurons. We show that reduced V-ATPase activity, either through direct inhibition or through ether lipid synthesis inhibition, markedly reduced the lysosomal accumulation of distinct lipids in cells from four distinct LSDs, suggesting that this could represent a general strategy to mitigate lysosomal lipid storage. Our findings (summarized in **Fig 9G**) thus place peroxisome-derived ether lipids and the V-ATPase as key regulators of lipid influx to lysosomes and as new targets to lower the lysosomal lipid burden in LSDs.

A substantial proportion of lysosomal lipids are ether lipids^54^, suggesting that they could govern key lysosomal functions. We found that ether lipids are key regulators of V-ATPase abundance and overall activity at lysosomes. Consistently, our observation that BA supplementation increases V-ATPase abundance at lysosomes may account for a recent report that plasmalogen phosphatidylethanolamine supplementation restores lysosomal acidification in cells subjected to fatty acid-induced stress^55^. Ether lipids may thus control V-ATPase abundance by regulating V_1_-V_0_ assembly, the trafficking of its subunits to lysosomes, or its stability at lysosomes, and future work will be required to distinguish these possibilities. Moreover, as the V-ATPase is present in other compartments, including the Golgi and synaptic vesicles, ether lipids may control the acidification of multiple organelles. This could have important implications for the pathophysiology of peroxisomal diseases with impaired ether lipid synthesis, such as rhizomelic chondrodysplasia punctata (RCDP) and Zellweger spectrum disorders (ZSD), which are characterized by severe developmental alterations^56–58^. Notably, mutations in genes encoding V-ATPase subunits can lead to symptoms that overlap with RCDP and ZSD features, such as developmental delays, intellectual disabilities, seizures, growth defects, and craniofacial dysmorphisms^59,60^. It will thus be important to test whether organelle acidification defects contribute to the pathophysiology of RCDP and ZSD.

Ether lipid deficiency was recently shown to promote the exocytosis of lysosomes^43^. We confirmed this effect in non-NPC cells, but found that this was not the case in NPC cells. This could mean that lysosomal cholesterol storage in NPC cells disrupts the machinery of lysosomal transport to the periphery or lysosome fusion with the plasma membrane. Consistently, lysosomes in NPC cells cluster in the perinuclear region^61^ and increased cholesterol content is linked to alterations in lysosomal fusion with other organelles^49^. Regardless, our results indicate that lysosomal exocytosis does not contribute to the diminished cholesterol storage observed in ether lipid-deficient NPC cells.

Altered lysosomal pH has been reported in several LSD models^43,62–64^, including NPC^65–67^, supporting that it could contribute to lysosomal dysfunction in these diseases. Here, we found that, compared with WT cells, NPC1^I1061T^ cells exhibited a mild hyper-acidification of lysosomes, accompanied by increased fluorescence in the Magic Red Cathepsin L and DQ Green BSA assays. These changes were reversed by ether lipid deficiency. Reduced lipid storage induced by ether lipid deficiency or direct partial V-ATPase inhibition may thus be linked to the normalization of lysosomal pH and degradative capacity. This is consistent with a study reporting decreased vacuolar pH in yeasts lacking the NPC1 homolog Ncr1, and increased acridine orange staining in NPC patient fibroblasts carrying the NPC1^I1061T^ mutation^65^. In the same study, treatment with the proton ionophore nigericin, which is expected to alkalinize lysosomes, led to a reduction of lysosomal cholesterol^65^.

V-ATPase inhibition was shown to promote the accumulation of undigested substrates in lysosomes^38–40^. Unexpectedly, in LSD cells with massive lysosomal lipid accumulation, partially inhibiting the V-ATPase produced the opposite effect by limiting lipid influx, thereby reducing storage. In NPC cells, this reduced influx is linked to decreased uptake of LDL and reduced ILV biogenesis in endosomes. Partial inhibition of the V-ATPase may slow or alter pH-dependent endo-lysosomal maturation, which could lead to both reduced uptake of LDL and blunted ILV formation. Two non-exclusive mechanisms could contribute to decreased LDL uptake. The LDL-LDLR dissociation in the endosomal pathway is pH-dependent^13^, so V-ATPase inhibition may alter LDLR recycling and availability at the plasma membrane. Alternatively, depletion of individual V-ATPase subunits was previously shown to impair CME^68^, which could be responsible for blunted LDL uptake. In addition, the formation of a subset of ILVs occurring on maturing endo-lysosomes could depend on their acidification^69,70^. As the delivery of fluid-phase endocytosed dextran to lysosomes was unchanged, this supports the idea that reduced V-ATPase activity selectively perturbs pH-sensitive mechanisms that promote lipid influx to lysosomes.

We established that partial inhibition of the V-ATPase and loss of ether lipid synthesis are sufficient to reduce lysosomal lipid storage in NPC, NPA, Fabry, and Tay-Sachs cells, suggesting that they could both be new actionable targets in LSDs. However, given the known importance of the V-ATPase and ether lipids in human health, further work and animal studies will be required to determine whether these restore cellular homeostasis, reduce lipid storage in vivo, and mitigate the toxic effect of lipid accumulations in lysosomes. Notably, we found that ether lipid-deficient NPC cells had improved mitochondrial morphology and membrane potential, suggesting that reducing lysosomal cholesterol storage through reduced V-ATPase activity is beneficial to cellular homeostasis. Further, it is notable that while total inhibition of the V-ATPase is lethal, partial inhibition is beneficial in specific contexts. A recent study found that partial inhibition of the V-ATPase mitigates mitochondrial dysfunction during defective mitochondrial translation, with low doses of V-ATPase inhibitors promoting cell fitness and survival in both cancer cell lines and patient-derived fibroblasts^71^. Therefore, the therapeutic value of targeting the V-ATPase in LSDs may depend on the degree of inhibition and will be a key parameter to test and define in vivo.

In conclusion, our study establishes ether lipids as key regulators of V-ATPase-dependent lysosomal acidification. We show that ether lipid deficiency drives the reduction of lysosomal cholesterol accumulation in NPC cells through a partial reduction in V-ATPase activity, which limits cholesterol influx to lysosomes. Importantly, both the inhibition of ether lipid synthesis and the direct partial inhibition of the V-ATPase are sufficient to reduce lysosomal lipid storage in cellular models of NPC, NPA, Fabry disease and Tay-Sachs disease. These findings support both approaches as potential strategies to mitigate the toxic effects of lysosomal lipid storage across multiple LSDs.

## Methods

### Antibodies, chemicals and reagents

Antibodies (supplier, catalogue number, dilution): mouse anti-LAMP1 (DSHB, H4A3, 1:200), mouse anti-CD63 (DSHB, H5C6, 1:200), rabbit anti-cathepsin D (21327-1-AP, Proteintech, 1:5000), rabbit anti-ATP6V0D1 (V_0_D1 subunit, 18274-1-AP, Proteintech, 1:5000), rabbit anti-ATP6V1E1 (V_1_E1 subunit, 15280-1-AP, Proteintech, 1:3000), mouse anti-β-actin (A1978, Sigma, 1:5000), mouse anti-AGPS (A-2 sc-374201, Santa Cruz, 1:1000), rabbit anti-FAR1 (NBP1-89847, Novus Biologicals, 1:1000), rabbit anti-GNPAT (14931-1-AP, Proteintech, 1:1000), mouse anti-GM2 (TCI chemicals, A2576, 1:2000), rabbit anti-ATP6V1A (V_1_A subunit, Proteintech, 17115-1-AP, 1:1000), rabbit anti-*S. cerevisiae* (8203-0050, Bio-Rad, 1:50), HRP-conjugated goat anti-rabbit and anti-mouse (111-035-003, 115-035-003; Jackson ImmunoResearch; 1:1000), donkey anti-rabbit and anti-mouse IgG conjugated to A488, A555 or A647 (A-21206, A-21202, A-31572, A32773, A-31573, A-31571; ThermoFisher; 1:1000).

Batyl alcohol (B402), U18666A (U3633) and Filipin (F9765), Sigma-Aldrich; AGPSi (AGPS-IN-1, HY-153910), MedChemExpress; Concanamycin A (2656), Tocris; TopFluor Cholesterol (810255), Avanti Research; Puromycin (A1113803), Gibco; Magic Red Cathepsin L Kit (ICT941), Bio-Rad; DQ Green BSA (D12050), LDL-Bodipy (BODIPY™ FL LDL, L3483), DiI-LDL (L3482), dextran-A488 10 kDa (D22910), dextran-A647 10 kDa (D22914), dextran-Oregon Green 488 (D7170), LysoTracker™ Green DND-26 (L7526) and LysoTracker™-Red-DND99 (L7528), Phalloidin-A647 (A22287), ThermoFisher.

### Plasmids

The following plasmids were used in this study: Lamp1-mCherry was a gift from Amy Palmer (University of Colorado Boulder, Boulder, CO, USA; #45147; Addgene), V_1_B2-mNeonGreen was a gift from Wilhelm Palm (Addgene plasmid # 228865; http://n2t.net/addgene:228865; RRID:Addgene_228865), SidK-GFP and SidK-mCherry were a gift from Michelle Maxson (The Hospital for Sick Children, Toronto) and were previously described^25^, Lamp1-mEmerald was a gift from Sergio Grinstein (The Hospital for Sick Children, Toronto), GFP-Rab5-Q79L was a gift from Nicolas Charlet-Berguerand (IGBMC, Strasbourg), GFP and mCherry were previously described^72,73^, pET28 His6-mEGFP-D4H, pET28 His6-mCherry-D4, pET28 His6-GFP-NT-Lys and pET28 His6-mCherry-NT-Lys were previously described^18,22^. GFP-EPS15-EH29 was previously described^49^. Plasmid DNA sequences were verified by Sanger sequencing (Eurofins).

### siRNAs

Control siRNA (D-001810-10) and siRNA targeting V_1_A (ATP6V1A, L-017590-01-0005), V_0_D1 (ATP6V0D1, L-019238-02-0005) and V_1_E1 (ATP6V1E1, L-011590-01-0005) were SMARTpool ON-TARGETplus purchased from Horizon Discovery.

### Cell culture and transfection

All cells were cultured at 37 °C in humidified air containing 5% CO_2_ in media supplemented with 10% FBS (Wisent): HEK293T and RAW264.7 in DMEM (4.5 g/L glucose) + GlutaMAX (Gibco); human fibroblasts in Ham’s F-10 (Gibco); RPE-1 in DMEM/F-12 1:1 (Gibco, 10565018).

Parental HEK293T and RAW264.7 cells were obtained from ATCC. For imaging, glass surfaces were coated overnight with poly-D-lysine (PDL, A3890401, Gibco), rinsed three times in PBS and dried for 1 h to promote HEK293T adherence. Primary skin fibroblasts from an apparently healthy donor (GM05659) and a patient affected by Fabry disease (GM00107, 10 years of age at sampling, c.485G>A mutation in exon 3 of the *GLA* gene, resulting in a premature stop codon (W162X) at the protein level) were obtained from Coriell Institute. Skin fibroblasts from a Niemann-Pick disease type A patient (1 year old, male, Japanese) were provided by Dr. H. Sakuraba (The Tokyo Metropolitan Institute of Medical Sciences, Tokyo, Japan); genomic DNA and cDNA analyses revealed that the *SMPD1* gene of the NPA patient has a homozygous A-to-G transition in the 3’ consensus acceptor splice site of intron 3, leading to abnormal splicing associated with a 57-nucleotide insertion just before exon 4 of mRNA and were previously described^22^. Skin fibroblasts from an NPC patient were a kind gift from Dr. Marie Vanier and correspond to patient #65 described in^20^. p53-null hTERT-RPE-1 (RPE-1) cells were previously described^74^. Plasmids and siRNAs were transfected with Lipofectamine 2000 (11668027) and Lipofectamine RNAiMAX (13778075, ThermoFisher), respectively, following the manufacturer’s instructions. Cells were processed for experiments 24 h after plasmids transfection and 72-96 h after siRNA transfection unless otherwise stated in the text or figure legends.

i^3^Neurons were produced and cultured as previously described^52^. Briefly, WTC11 iPSCs stably harboring human neurogenin-2 transgene (NGN-2) under a tetracycline-inducible promoter were cultured in mTeSR™ Plus medium (STEMCELL Technologies) in Matrigel (356231, Corning) coated dishes with everyday medium change. For differentiation, iPSCs were dissociated with accutase and seeded on Matrigel-coated 10 cm dishes at 12 × 10⁶ cells per dish in induction medium containing doxycycline (2 µg/mL) to induce NGN-2 expression. The induction medium was changed 24 h and 48 h after plating. 96 h after plating, differentiating cells were dissociated with accutase and plated on PDL-coated dishes or glass imaging chambers in neuronal medium (BrainPhys neuronal medium, STEMCELL Technologies, 05790) containing B27 supplement (Gibco, 17504044), BDNF (PeproTech, 450-02) at 10 ng/mL, NT-3 (PeproTech, 450-03) at 10 ng/ml, laminin (Gibco, 23017015) at 1 μg/mL, and doxycycline (Sigma) at 2 µg/mL. Half-medium changes were performed every 3 days. For CRISPR interference in i^3^Neurons, sgRNAs targeting *AGPS* (sgAGPS-1: 5’ GTCCGGGCGGCAGCACAAGG 3’ and sgAGPS-2: 5’ GGGAGGCTGCGGGTTCTCTC 3’) and non-targeting sgControl (sgControl: 5’GTCGTCCCCTCGCGCAATAG 3’) were introduced by lentiviral transduction into iPSCs stably expressing dCas9-KRAB^53^; transduced cells were selected, expanded, and knockdown validated by western blot. Transfection of i^3^Neurons was performed at day 3 after induction using the Neon transfection system (ThermoFisher) using the following parameters: 1500, V 10 ms, 3 pulses.

### CRISPR-Cas9 knockout screen

A genome-wide CRISPR knockout screen was performed in HEK293T cells haploid at the *NPC1* locus and carrying the p.I1061T variant^75^. Cells were transduced with the lentiviral TKOv3 library (18,053 protein-coding genes; Addgene #90294^76^). In brief, a total of 80 million cells were seeded across ten 15 cm dishes. The following day, cells were transduced with the lentiviral library, targeting 35% transduction efficiency. At 24 h after transduction, the cells were treated with puromycin (2 μg/mL) for 4 days, with the selection medium changed every two days. Cells were then propagated for a further 7 days to allow recovery of the NPC1-associated phenotype while maintaining at least 12 million cells (>168-fold library coverage, LFC). For functional assay, 12 million cells (>168 LFC) were collected as the T0 reference sample, and the same number was seeded for each of three replicates. After 24 h, cells were incubated with 2 μg/mL of LysoTracker™ Green DND-26 for 1 h at 37°C. Cells were subsequently washed with phosphate-buffered saline (PBS), trypsinized, and collected by centrifugation at 300 x g for 3 min. Cell pellets were resuspended in FACS buffer containing 2% FBS and 2.5 mM EDTA in PBS. Cells were sorted into the bottom 15% LysoTracker-low (Low) gates or unsorted.

Preparation of samples for next-generation sequencing was performed as previously described^77^. Briefly, genomic DNA was amplified in two sequential PCRs using LCV2 primers and then indexed primers with NEBNext Ultra II Q5 Master Mix (M0544, New England Biolabs), with gel purification between steps (GeneJET Gel Extraction Kit, K0691, Thermo Scientific), and sequenced on an Illumina NovaSeq SP-100. Genes were considered hits if they met the following criteria: LFC >0.5 or <-0.5, p < 0.001 and FDR < 0.1.

### CRISPR-Cas9 gene editing

WT and NPC1^I1061T^ HEK293T cells were transfected with a recombinant SpCas9 protein (R20SPCAS9HC, Synthego) and corresponding sgRNA using the Neon electroporation system, followed by single-cell sorting into a 96-well plate. Clonal cell lines were screened for large deletions and frameshifting mutations using Sanger sequencing and knockouts were confirmed by western blot.

To generate *HEXA* KO RPE-1 cells, a pair of sgRNAs was designed to excise a 4.7 kb genomic fragment spanning exons 7–11. Each sgRNA was cloned individually into a pU6 vector co-expressing SpCas9 and a puromycin resistance cassette. Cells were transfected with both constructs and subjected to puromycin selection, followed by single-cell sorting. Clonal cell lines were screened for the deletion, and loss of HexA activity was confirmed by fluorescent imaging of GM2 accumulation and MUG/MUGS enzymatic assay.

sgRNAs (Synthego) were: *AGPS:* 5’-GAATGGATCCAAAATACCCT-3’ and 5’-GAATATCTATGGCAATATCG-3’; *GNPAT:* 5’-AACTGATACTAATTGGGACA-3’ and 5’-ATGGCTAAAAGGCTTAACCC-3’; *FAR1:* 5’-CATCGATTGTTGGTGCCAGT-3’ and 5’-AATATGCTTGCGATTACAGT-3’; *HEXA:* 5’-CCCTGACACCAAAGGGCTAT-3’ and 5’-GCTCTCCTTGCTAACCAAAGG-3’.

### Mass spectrometry-based lipidomics analysis

Lipid extraction followed by mass spectrometry was performed as previously described^78^. Briefly, lipids were extracted using a methanol/MTBE biphasic method, dried under vacuum and stored at -80°C. Lipids were then reconstituted in acetonitrile/2-propanol (1:1) before analysis. Lipidomics was performed using an Orbitrap IQ-X Tribrid mass spectrometer coupled to a Vanquish Horizon UHPLC system (ThermoFisher), with positive/negative-ion polarity switching (3.5 kV and -2.5 kV). Separation was performed using a Waters ACQUITY UPLC CSH C18 column (100 x 2.1 mm, 1.7 µm) at 65 °C and 250 µL/min, with mobile phases of acetonitrile/water (60:40) and 2-propanol/acetonitrile (90:10), both containing 0.1% formic acid and 10 mM ammonium formate, over a 15–99% B gradient. Full-scan MS1 was acquired at 60,000 resolution and data-dependent MS/MS at 30,000 with stepped normalized collision energies (20, 30, 40). Five iterative MS/MS runs were performed using AcquireX (Xcalibur, ThermoFisher). For the analysis, all calculations were performed in R (version 4.6.2) using the R packages “limma”^79^ and “wrMisc” (doi:10.32614/CRAN.package.wrMisc). Each lipidomics dataset was filtered to remove all lines with any missing values. Then, statistical testing was performed using a moderated t-test (from limma), multiple-testing correction was applied using the Benjamini-Hochberg procedure.

### β-hexosaminidase A activity assay

4-methylumbelliferyl 6-sulfo-2-acetamido-2-deoxy-β-D-glucopyranoside (MUGS), which releases 4-methylumbelliferone (MU) fluorophore upon hydrolysis by HexA, was used to assess HexA activity in cell lysates. 5 µg of protein (BCA assay) from cell lysate was diluted in citrate phosphate buffer (pH 4.5) and incubated with 3.2 mM MUGS substrate (Toronto Research Chemicals) at 37°C for 1 h. Reactions were stopped with 100 mM 2-amino-2-methylpropanol (08581, Sigma-Aldrich) and fluorescence was measured (Ex: 360 nm, Em: 450 nm) using a Synergy Neo2 microplate reader. Parallel reactions with the MUG substrate, which reports total β-hexosaminidase activity, were used for normalisation, and the MUGS/MUG ratio expressed relative to WT cells.

### Western blot

Cells were rinsed with PBS and then scraped in lysis buffer (100 mM Tris HCl, pH 7.5, 1% SDS) containing a protease inhibitor cocktail (Roche). Protein extracts were sonicated at 4°C three times for 5 s each, with 1 s interval pulses, at 35% amplitude (Bioblock Scientific, Vibra-Cell 75041). Lysates were centrifuged at 21,000 g for 15 min at room temperature. The supernatant was then collected, and its protein concentration was determined using the BCA assay kit (Thermo Fisher Scientific). After addition of 4x loading buffer (250 mM Tris-HCl pH 6.8, 8% SDS, 40% glycerol, 0.04% bromophenol blue, 100 mM DTT), lysates were heated at 95°C for 5 min before loading onto SDS-PAGE gels. For western blot using the anti-CD63 antibody (DSHB, H5C6), as the antibody requires intact disulfide bonds in CD63, DTT was omitted from the loading buffer. Western blot analyses were performed as previously described^80^.

### Lysosome labelling

Cells were incubated in regular culture medium containing 50 nM LysoTracker-red-DND99 (ThermoFisher) for 30 min at 37°C, or 1 µM cresyl violet (Sigma) in HBSS for 3 min at 37°C^72^, and were then rinsed twice with PBS if fixed with PFA or with HBSS or culture medium for live imaging.

Lysosomes were also stained with fluorescent 10 kDa dextran (ThermoFisher) by incubating cells for 5 h in culture medium containing 0.1 mg/mL dextran. Cells were then rinsed twice and chased overnight in appropriate medium to allow the dextran to fully reach lysosomes before imaging or fixation.

### Ratiometric lysosomal pH measurement and V-ATPase activity

To measure steady-state lysosomal pH, lysosomes were loaded as described above using 10 kDa dextran conjugated to the pH-sensitive Oregon Green 488 fluorophore (pKa = 4.6) and to pH-insensitive Alexa-647 (A647) fluorophore. Cells were imaged in Hanks’ Balanced Salt Solution (HBSS) and the ratio between Oregon Green 488 and A647 was calculated for each cell. Fluorescence ratio values were converted to pH values by sequentially incubating cells for 5 min in isotonic K^+^ solutions (143 mM KCl, 5 mM glucose, 1 mM MgCl_2_, and 1 mM CaCl_2_) of different pH values (pH 4.5, buffered with 20 mM acetic acid; pH 5.5, 6.5, and 7.5 solutions buffered with 20 mM MES), containing 10 µM nigericin (Sigma) and 5 µM monensin (Sigma).

For lysosomal V-ATPase activity, lysosomal pH was measured as previously described^25^, using the aforementioned method for 2 min immediately after V-ATPase inhibition using 500 nM concanamycin A (Tocris). The V-ATPase activity was taken as the initial rate of alkalinization (ΔpH/min) following inhibition.

### Phagocytosis

Opsonized *S. cerevisiae* were used as prey for RAW264.7 macrophages. A 100 mL culture of S. cerevisiae in log phase was centrifuged (5000 × g, 10 min), resuspended in PBS, heat-killed for 1 h at 65 °C, washed, and resuspended in borate buffer to 10% (v/v). 500 µL of 10% yeast suspension was washed with PBS and opsonized with 10 µL of rabbit anti-*S. cerevisiae* IgG for 1 h at 37°C under agitation. Yeasts were then washed twice with PBS and resuspended in 1 mL of PBS. Phagocytosis was induced by incubating RAW264.7 cells with a 10-fold dilution of opsonized yeast in regular medium and synchronized by centrifugation (10 s at 300 g). RAW264.7 cells were pre-treated with AGPSi (100 µM, 4 days) or ethanol as vehicle; concanamycin A (500 nM) was added 1 h after synchronization. Cells were then fixed at 0, 4, and 8 h post-synchronisation and opsonized prey were stained using a fluorescent anti-rabbit antibody. The mean fluorescence intensity per prey per cell was then measured to quantify phagocytic degradation and the total area of the fluorescent signal of the prey was measured to evaluate phagosome resolution^31^.

### Fluorogenic assays for lysosomal activity

To monitor lysosomal degradative capacity, cells were incubated with 10 µg/mL DQ Green BSA for 5 h, were then washed twice, fixed with PFA and coverslips were mounted on glass slides after nuclei staining with DAPI. The mean fluorescence intensity per cell was normalized to WT cells. For the Magic Red cathepsin L assay, cells were incubated with the Magic Red cathepsin L substrate according to the manufacturer’s instructions for 15 min, washed twice and imaged live. A threshold was applied to quantify mean fluorescence intensity in Magic Red-positive vesicles.

### Immunofluorescence

Cells were grown on glass coverslips (#1.5 thickness) and fixed with 4% PFA in PBS for 15 min. Cells were then permeabilized with 50 μg/mL digitonin in PBS for 10 min, blocked for 30 min in blocking buffer (1% BSA in PBS), and incubated overnight at 4°C with primary antibodies in blocking buffer. After three PBS washes (5 min) cells were incubated with secondary antibodies for 45 min in blocking buffer at room temperature. Cells were then washed three times in PBS, nuclei were stained using DAPI (1 μg/mL in PBS) and coverslips were then mounted on glass slides using ProLong™ Gold Antifade Mountant (P36934, ThermoFisher).

### Lipid staining

GFP-D4H, GFP-NT-Lys and mCherry-NT-Lys probes were produced from pET28 His6 constructs in *E. coli* BL21(DE3) and purified on HisTrap HP columns (ÄKTA Start, GE Healthcare) as previously described^18^. Probes were concentrated (Amicon Ultra-15, 50 kDa, Merck), quantified by UV spectroscopy and stored at −20°C in 50% glycerol. StxB-Cy3 was generously provided by Dr. Ludger Johannes (Institut Curie). Lipid staining using these probes was performed on fixed cells that were permeabilized with a 5 s bath in liquid nitrogen (LN_2_).

After 30 min incubation in blocking buffer, cells were incubated with the probes at 10 μg/mL in blocking buffer for 1 h at room temperature. Cells were then washed twice with PBS and fixed again using 4% PFA (in PBS) for 15 min. Cells were then processed for immunofluorescence staining as described above or directly mounted on slides. For cholesterol staining using filipin (F9765, Sigma-Aldrich), fixed cells cultured on coverslips were permeabilized and stained with 0.5 mg/mL filipin in PBS for 20 min. Cells were then washed twice, and blocking and subsequent immunostaining were performed as described above. To quantify the lysosomal accumulation of lipids, a mask was made using the anti-LAMP1 signal and the mean fluorescence intensity of the lipid probe was measured in this mask and normalized to that of control cells.

### Cholesterol influx

To evaluate cholesterol influx to lysosomes, cells were treated with 2 μg/mL U18666A in regular culture medium and PFA fixed at the indicated times. Cholesterol was stained with GFP-D4H and lysosomes by anti-LAMP1 immunostaining. The mean fluorescence intensity of GFP-D4H was measured within the LAMP1 mask.

For TF-Cholesterol, cells were cultured in medium containing 5% lipoprotein-deficient serum (LPDS) in the presence of 0.5 μM TF-Cholesterol for the times indicated in the text or figure legends. The mean fluorescence intensity of TF-Cholesterol in lysosomes, marked by overnight-chased dextran-A647 or LysoTracker-red-DND99, was then measured. A lysosomal accumulation index was calculated per cell as the mean TF-Cholesterol intensity in lysosomes divided by its total cellular intensity.

### LDL endocytosis

To monitor the uptake of LDL, cells cultured on glass-bottom imaging chambers were rinsed with serum-free medium to remove lipoproteins from the medium and were then cultured for 1 h in 10% LPDS medium with 25 µg/mL LDL-Bodipy or DiI-LDL, as indicated. Cells were then rinsed with HBSS and imaged immediately in HBSS at 37°C. Where the lysosomal LDL signal was quantified, lysosomes were pre-labelled by an overnight chase with fluorescent dextran.

### Mitochondrial morphology and TMRM

Mitochondrial morphology was quantified as previously described^73^ with the exception that a region of interest (ROI) of 56.25 µm² was selected. Z-stack images (step size 0.2 µm, 5 steps) were used. Maximum intensity projection images were used for quantification. TMRM (Tetramethylrhodamine, Methyl Ester, Perchlorate) was used to evaluate mitochondrial membrane potential, in its non-quenching mode. Cells were incubated with 25 nM TMRM in regular medium and were imaged after 1 h of incubation. The mean fluorescence intensity of TMRM in the TMRM-positive mask was quantified.

### Lentivirus production and infection

Lentivirus production was performed as previously described^80^. Briefly, HEK293T cells were transfected with three packaging plasmids (pLP1, pLP2, and pLP/VSVG from Invitrogen) along with pLenti PGK PuroR vectors. Viral supernatants were filtered through a 0.45 µm membrane, supplemented with 10 µg/mL polybrene and 20 mM HEPES, and then used to infect human iPSCs.

### Cholesterol efflux and lysosomal exocytosis

Cells were cultured in medium containing 5% LPDS and fixed after 0, 24 and 48 h, and cholesterol was stained with GFP-D4H and lysosomes using an anti-LAMP1 antibody. Mean GFP-D4H intensity in lysosomes was measured and efflux expressed as the slope of its decrease per 24 h.

Late endosomal/lysosomal exocytosis was monitored using different assays. Briefly, conditioned medium from cells at 60–70% confluency, incubated for 24 h in EV-free medium (prepared by overnight centrifugation, 100,000 g)^44^ was cleared by sequential centrifugation (300 g, 10 min; 2,500 g, 20 min), concentrated on a 10 kDa Amicon filter (Merck), cleared again (2,000 g, 10 min; 10,000 g, 30 min), and ultracentrifuged (100,000 g, 70 min, Beckman XL-70 centrifuge with a SW28 rotor) in Beckman thin-wall tubes. The pellet was resuspended in PBS and centrifuged a second time (100,000 g, 70 min). The EV pellet was then resuspended in PBS, the number of EVs was counted using nanoparticle tracking analysis and analyzed by anti-CD63 western blot loading equal numbers of EVs.

Second, exocytosis events were quantified in cells overexpressing CD63-pHluorin by TIRF microscopy (see Imaging) at 37 °C and 5% CO_2_. Events were defined as sudden, immobile pHluorin bursts at the plasma membrane followed by a progressive decrease in fluorescence intensity.

Finally, mature cathepsin D, which is released in the extracellular space by lysosomal exocytosis, was monitored in conditioned media of cells. Cells were cultured in 60 mm petri dishes. They were then placed in culture medium devoid of serum in the presence of 0.1% BSA for 24 h. The conditioned medium was then collected and proteins were concentrated using 4 volumes of acetone and allowed to precipitate at 4°C. After centrifugation, pellets were resuspended directly in loading buffer and loaded on SDS-PAGE gels.

### Imaging

Most images were acquired using a CSU-W1 spinning disk Nikon Eclipse Ti2 microscope (Nikon) that was equipped with Nikon Plan Apo Lambda D 100x/1.45oil WD 0.13 mm and MetaMorph software (Molecular Devices). When cells were imaged live, they were placed in a controlled temperature environment (37°C, 5% CO_2_). In addition, when indicated in the text, some images were acquired using a Zeiss LSM980 laser scanning confocal microscope equipped with an Airyscan 2 module, with a 63× oil immersion objective lens, 1.3 NA (Zeiss) and using Zen 3.3 (Zeiss) software; a Leica DM6000B microscope with a HC PLAN APO CS 63x/1.40-0.6oil WD 0.1 mm and a Chameleon Vision II (Femtosecond Ti:Sapphire Laser with Dispersion Precompensation) - 680 nm-1080 nm tuning range multiphoton laser was used to image filipin; a Leica DMi8 equipped with a HC Plan Apo 100x/1.47oil WD 0.1 mm TIRF objective was used for TIRF microscopy. Only cells with comparably low fluorescence intensity were imaged and analyzed, so that cells with similar expression levels were compared and overexpression artifacts avoided.

### Graphing and figure assembly

Graphs were generated in GraphPad Prism 8.0. The brightness and contrast of microscopy images were adjusted using ImageJ for presentation purposes, and figures and cartoons were made and assembled using Illustrator CS6 (Adobe).

### Statistics and reproducibility

All statistical tests were performed using GraphPad Prism 8.0 and are described in the figure legends. Data distribution was assumed to be normal, but this was not formally tested. p < 0.05 was considered statistically significant. All graphs show the mean ± SEM from at least three independent experiments and the mean of each experiment is shown (unless specified in the legends).

## Data availability

All data are available from the corresponding authors upon request. The results of the CRISPR KO screen and lipidomic data are provided as supplementary data.

## Supplementary data

Supplementary data 1: Results of the CRISPR KO screen, HEK293T NPC1^I1061T^ cells low LysoTracker fluorescence vs unsorted.

Supplementary data 2: Lipidomic analysis of HEK293T WT, *AGPS* KO, NPC1^I1061T^ and NPC1^I1061T^ *AGPS* KO cells.

## Acknowledgments

We thank the members of the Molecular and Cellular Biology of Breast Cancer team (IGBMC), Ivakine and Kim labs (SickKids) for helpful advice and discussions. We thank Elvire Guiot and Erwan Grandgirard from the Imaging Center of the IGBMC (ICI) for help with the facility instruments. We thank the IGBMC PluriCell East (Amelie Freismuth) and Mediaprep facilities (Denis Fumagalli). This work was supported by grants from the Fondation de France (00172694 / WB-2025-59439) and the Agence Nationale de la Recherche ANR (ANR-26-CE13-1203), and PI Prep School seed funding (SickKids) to M.B. This work was supported by the Canadian Institutes of Health Research (CIHR Project Grant 462511) and Niemann-Pick Canada to E.A.I.

---

**Supplementary figure 1:**
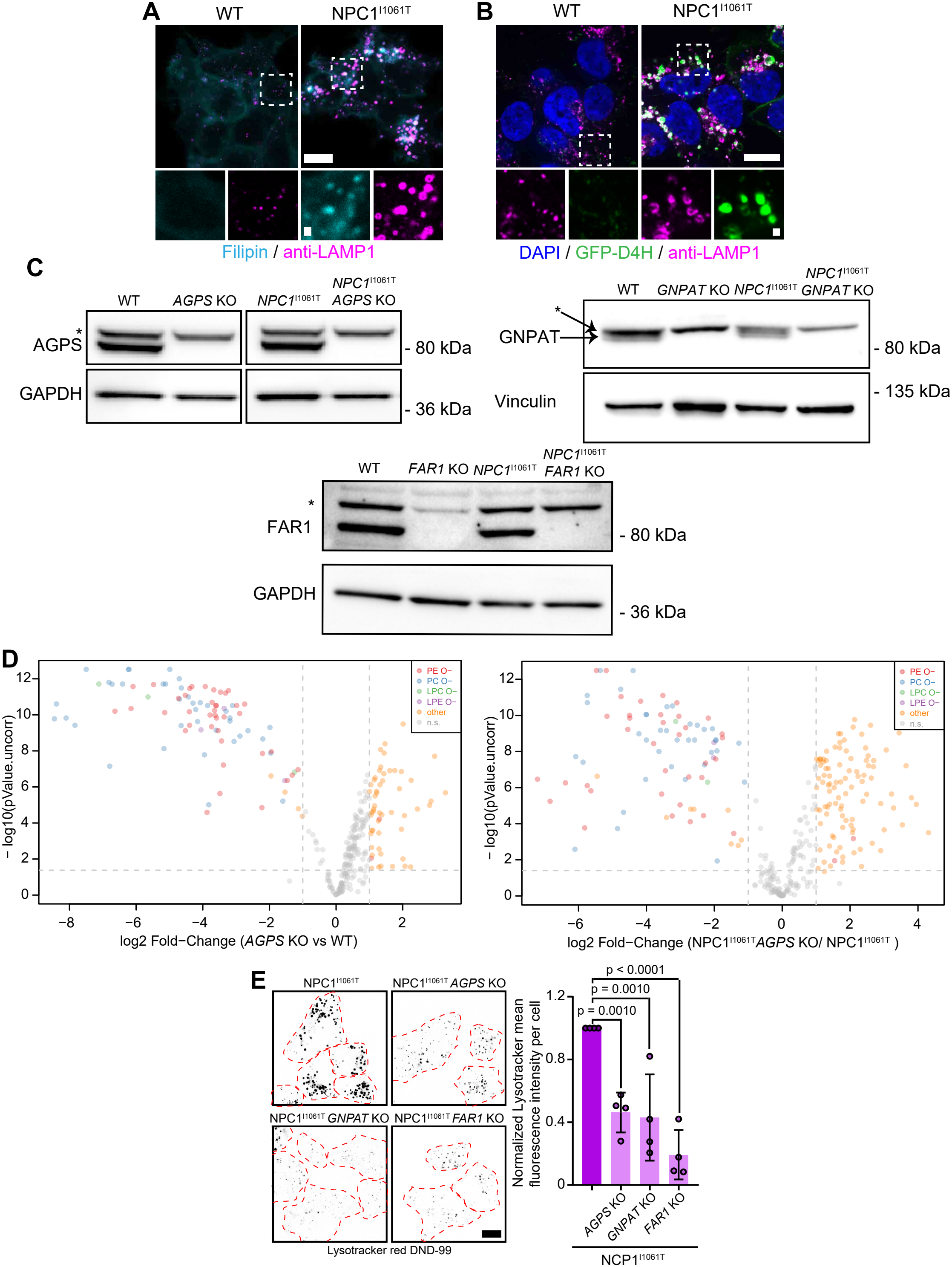
Validation of lysosomal cholesterol accumulation in NPC1^I1061T^ HEK293T cells and of ether lipid deficiency in *AGPS* KO and NPC1^I1061T^ *AGPS* KO cells. **A** WT and NPC1^I1061T^ HEK293T cells stained with filipin (cholesterol) and lysosomes (anti-LAMP1). **B** WT and NPC1^I1061T^ HEK293T cells stained with GFP-D4H (cholesterol) and lysosomes (anti-LAMP1). **C** Western blots validating *AGPS*, *GNPAT* and *FAR1* KO in WT and NPC1^I1061T^ HEK293T cells. Asterisks indicate non-specific bands. **D** Volcano plot of lipidomic analysis performed on the indicated cells. Dashed lines indicate significance thresholds. Ether lipids (O-), which are color-coded by species, are strongly depleted in *AGPS* KO and NPC1^I1061T^ *AGPS* KO cells. **E** Live HEK293T NPC1^I1061T^ and ether lipid-deficient NPC1^I1061T^ *AGPS* KO, NPC1^I1061T^ *GNPAT* KO and NPC1^I1061T^ *FAR1* KO cells stained with LysoTracker red DND-99 and quantification of the normalized mean LysoTracker fluorescence intensity in these cells. **A-C**, **E** Data are representative of at least three independent experiments. Scale bars: 10 µm and 1 µm (insets). **E** Each data point represents the mean of one independent experiment; bars show mean ± SEM, with 14 to 36 cells per condition analyzed in each experiment. **E** One-way ANOVA with Holm-Sidak’s multiple comparisons test.

**Supplementary figure 2:**
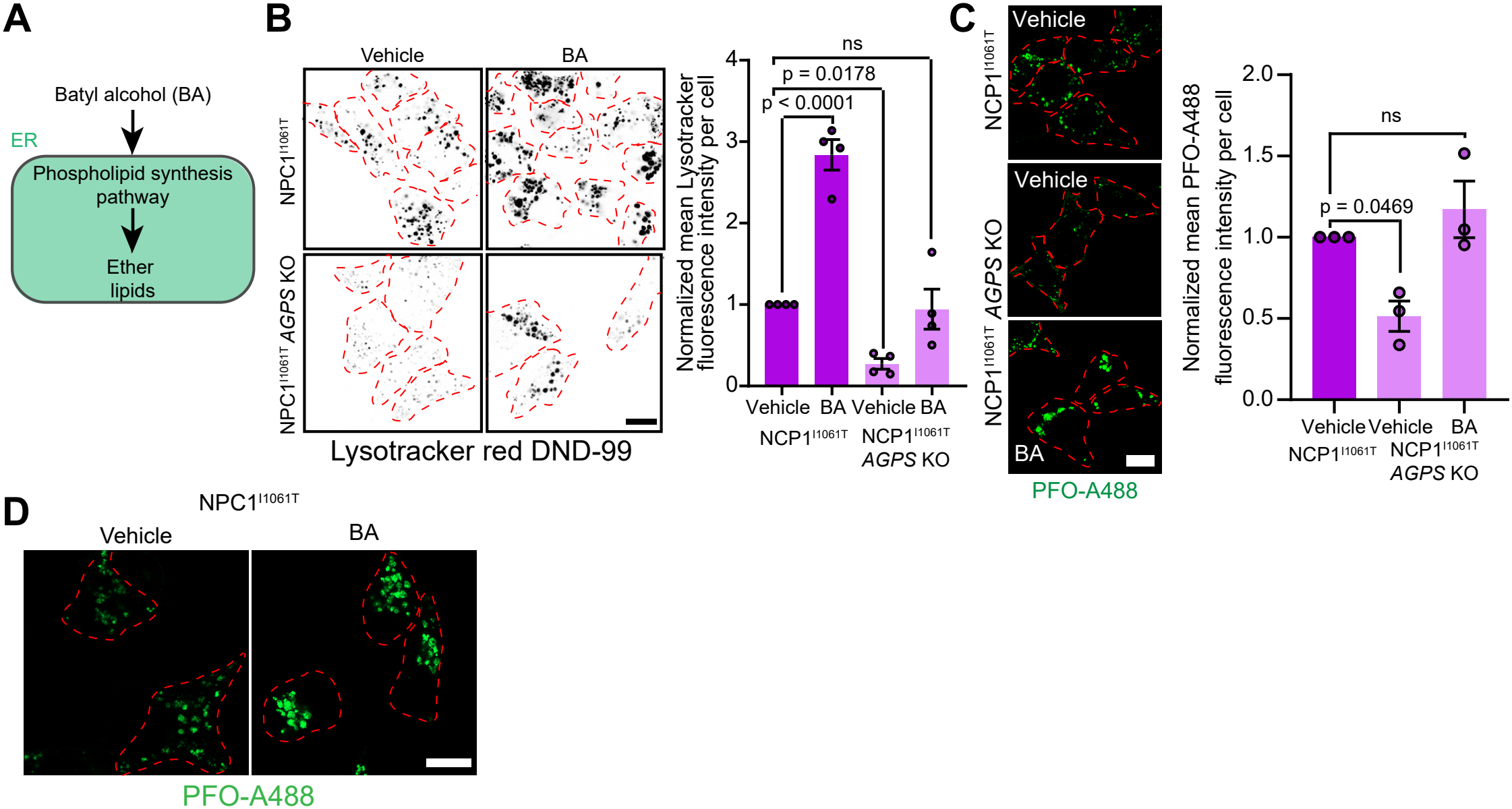
Lysosomal cholesterol storage reduction in ether lipid-deficient NPC1^I1061T^ *AGPS* KO HEK293T cells is rescued by treatment with the ether lipid precursor batyl alcohol. **A** Cartoon representation of the ether lipid supplementation using batyl alcohol (BA). **B** Live HEK293T NPC1^I1061T^ and ether lipid-deficient NPC1^I1061T^ *AGPS* KO cells treated with BA (20 µM, 4 days) or with vehicle control and stained with LysoTracker red DND-99. Quantification of the normalized mean LysoTracker fluorescence intensity in these cells. Two-way ANOVA, Dunnett’s multiple comparisons test. **C** HEK293T NPC1^I1061T^ and ether lipid-deficient NPC1^I1061T^ *AGPS* KO cells treated with BA (20 µM, 4 days) or with vehicle control and stained with the cholesterol probe PFO-A488. Quantification of the normalized mean PFO-A488 fluorescence intensity per cell. One-way ANOVA with Holm-Sidak’s multiple comparisons test. **D** Representative images of NPC1^I1061T^ HEK293T cells that were treated with BA (20 µM, 96 h) or with a vehicle control and that were stained with PFO-A488 (Cholesterol). Cells are outlined in red. **B-D** Data are representative of at least three independent experiments. Scale bars: 10 µm. **B-C** Each data point represents the mean of one independent experiment; bars show mean ± SEM, with **B** 13 to 27 cells, **C** 11 to 18 cells per condition analyzed in each experiment.

**Supplementary figure 3:**
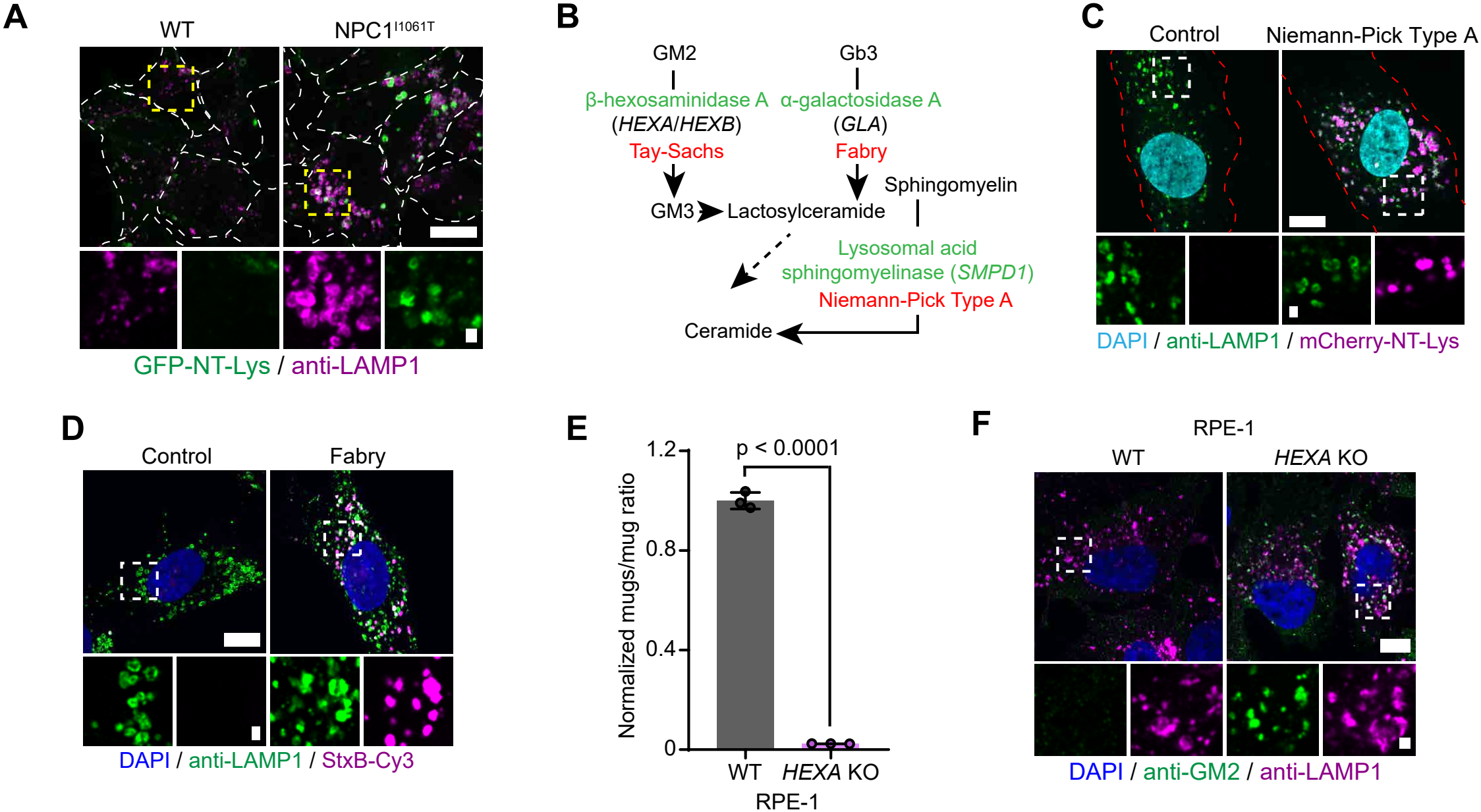
Primary and secondary lysosomal lipid accumulations in NPC, NPA, Fabry and Tay-Sachs cell models. **A** WT and NPC1^I1061T^ HEK293T cells showing the secondary accumulation of sphingomyelin in NPC lysosomes, stained with GFP-NT-Lys and anti-LAMP1 antibody. **B** Cartoon representation of the lysosomal degradation pathway of GM2 ganglioside, globotriaosylceramide (Gb3) and sphingomyelin. Lysosomal enzymes involved are shown in green and diseases associated with their loss-of-function are shown in red. **C** Sphingomyelin (mCherry-NT-Lys) and lysosomal (anti-LAMP1) staining in human skin fibroblasts from a healthy individual (control) and an NPA patient. **D** Gb3 (StxB-Cy3) and lysosomal (anti-LAMP1) staining in human skin fibroblasts from a healthy individual (control) and a Fabry patient. **E** The activity of HEXA in protein lysate from WT and *HEXA* KO RPE-1 cells was evaluated using the MUGS/MUG enzymatic assay. The graph shows the normalized MUGS/MUG ratio from three independent experiments. Two-sided paired t-test. **F** GM2 (anti-GM2) and lysosomal (anti-LAMP1) staining in WT and *HEXA* KO (Tay-Sachs model) RPE-1 cells. **A**, **C**, **D**, **F** Images are representative of at least three independent experiments. Scale bars: 10 µm and 1 µm (insets).

**Supplementary figure 4:**
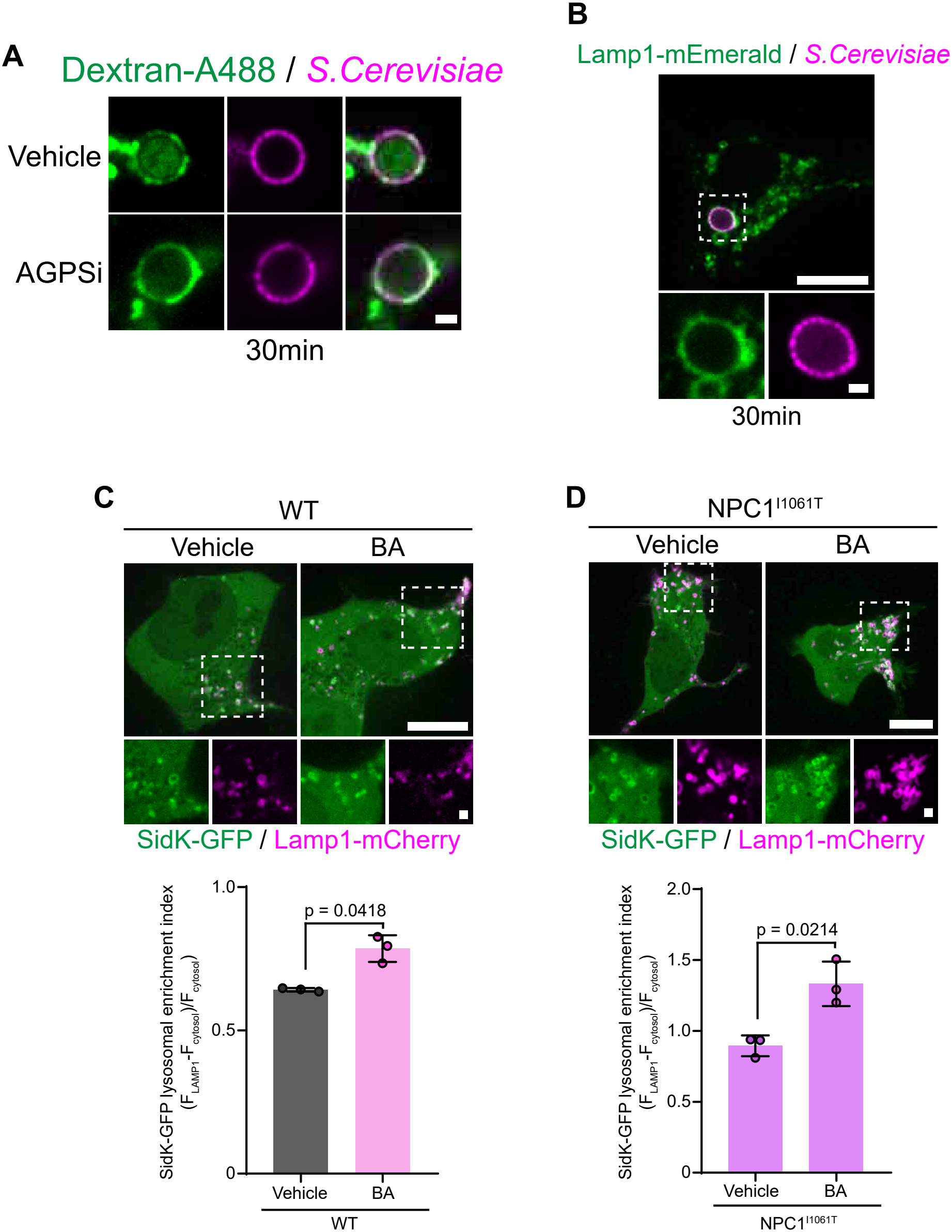
Phagolysosome formation timing and effect of BA treatment on the abundance of the V-ATPase on lysosomes. **A-B** Fusion of lysosomes (LAMP1) with phagosomes containing opsonized *S. cerevisiae* after 30 min of phagocytosis was evident as phagosomes were positive for (**A**) overnight-chased dextran-A488 and (**B**) overexpressed Lamp1-mEmerald. **C-D** Representative images of (**C**) WT and (**D**) NPC1^I1061T^ HEK293T cells overexpressing the V-ATPase biosensor SidK-GFP and Lamp1-mCherry (lysosomes) and treated with BA (20 µM, 96 h) or with vehicle control. Quantification of the SidK-GFP lysosomal enrichment. **A-D** Images are representative of at least three independent experiments. Scale bars: 10 µm and 1 µm (insets). **C-D** Each data point represents the mean of one independent experiment; bars show mean ± SEM, with **C** 5 to 8 cells, **D** 3 to 12 cells per condition analyzed in each experiment. **C-D** Two-sided paired t-test.

**Supplementary figure 5:**
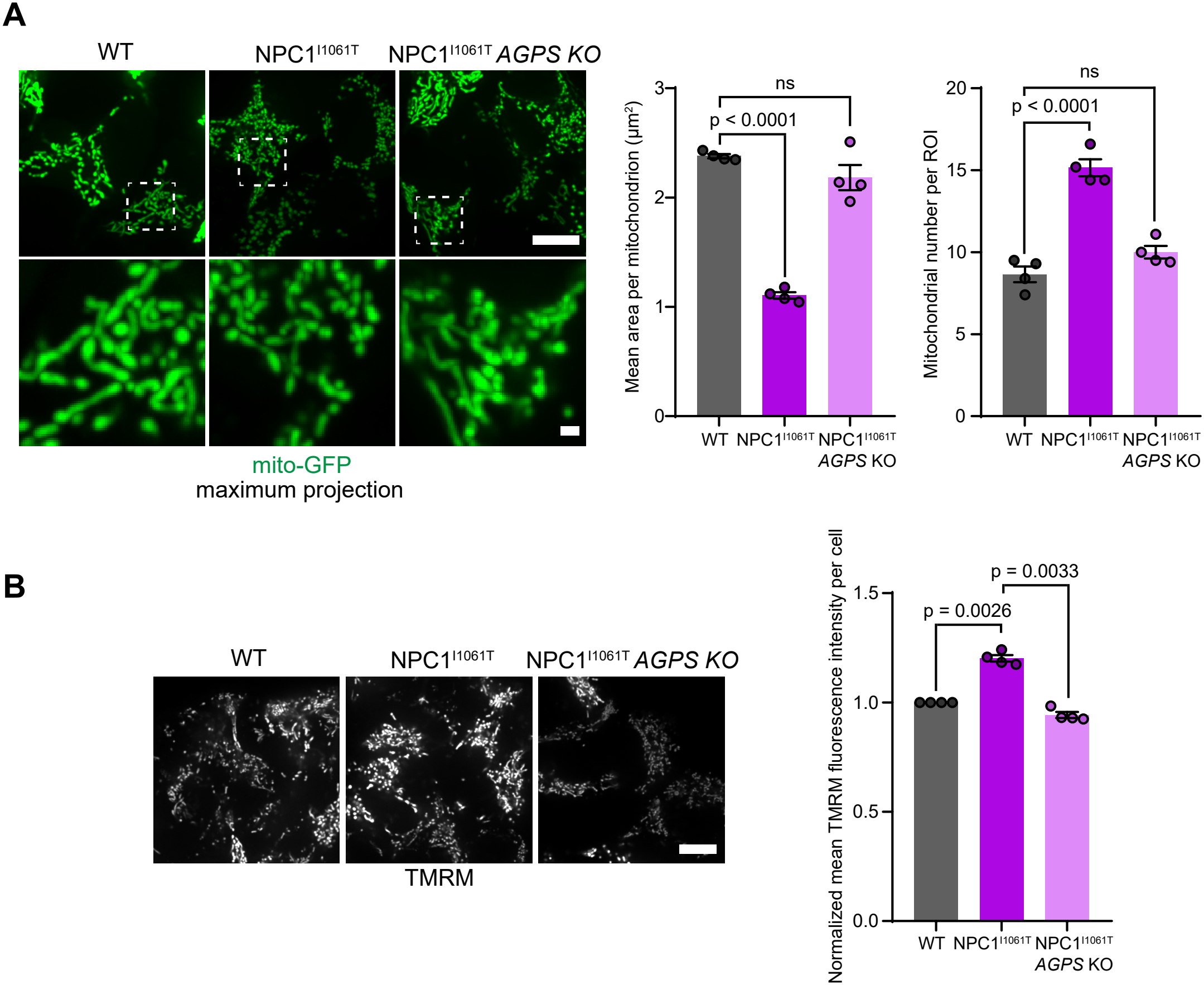
Ether lipid deficiency reverses mitochondrial alterations in NPC cells. **A** WT, NPC1^I1061T^ and NPC1^I1061T^ *AGPS* KO HEK293T cells expressing mito-GFP. Quantification of the mean area per mitochondrion and number of mitochondria per ROI. **B** WT, NPC1^I1061T^ and NPC1^I1061T^ *AGPS* KO HEK293T cells treated with TMRM (25 nM, 1 h in regular medium). Quantification of the mean TMRM fluorescence intensity per cell. **A-B** Images are representative of at least three independent experiments. Scale bars: 10 µm and 1 µm (insets). Each data point represents the mean of one independent experiment; bars show mean ± SEM, with **A** 10 to 15 cells, **B** 20 cells per condition analyzed in each experiment. One-way ANOVA with Holm-Sidak’s multiple comparisons test.

**Supplementary figure 6:**
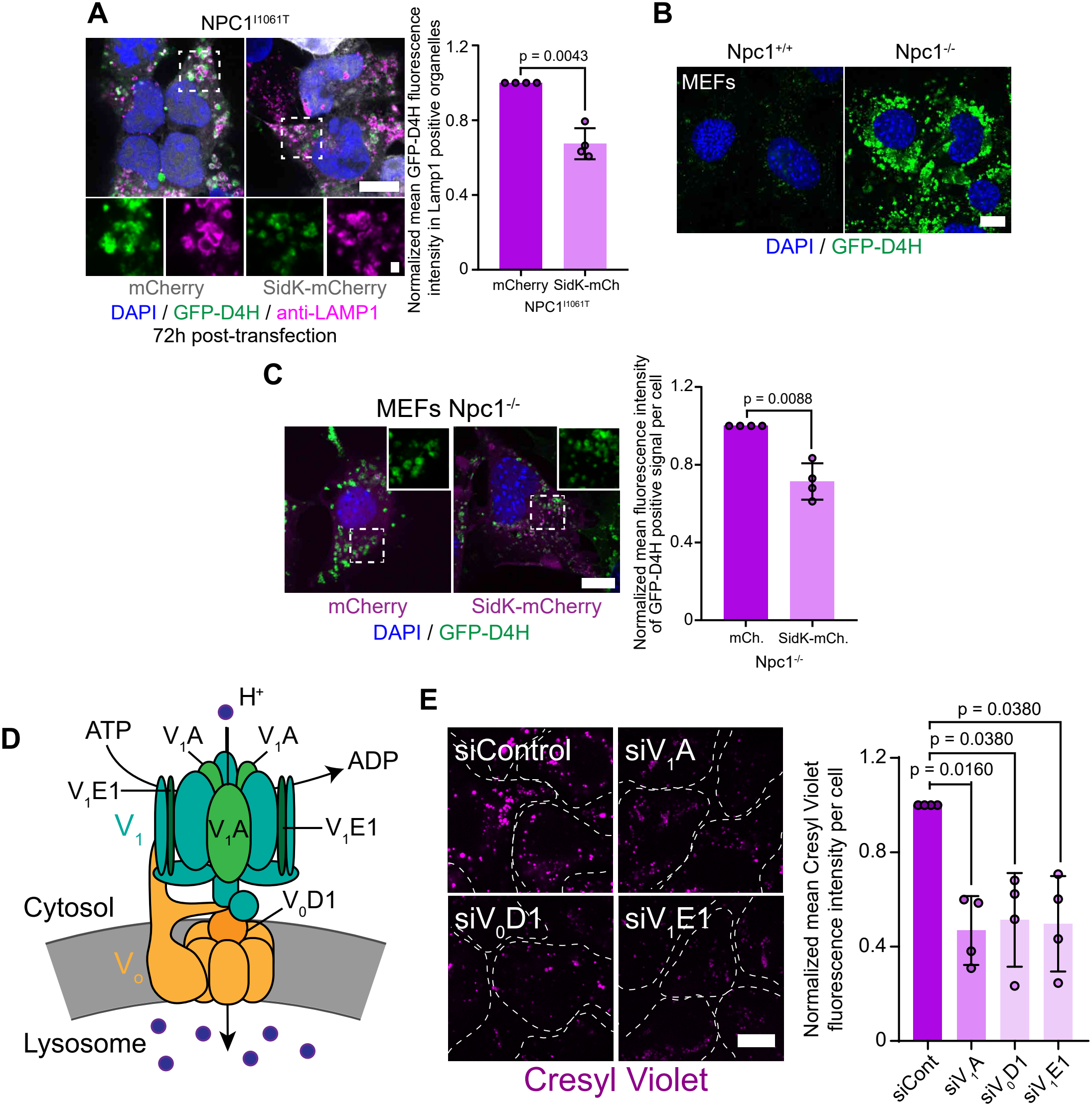
Partial inhibition of the V-ATPase using the protein inhibitor SidK leads to reduced lysosomal cholesterol accumulation in NPC cells. **A** NPC1^I1061T^ HEK293T cells overexpressing the V-ATPase inhibitor SidK-mCherry and stained for cholesterol (GFP-D4H) and lysosomes (anti-LAMP1). Quantification of the normalized mean GFP-D4H fluorescence intensity in LAMP1-positive organelles. **B** Intracellular cholesterol (GFP-D4H) staining in Npc1^+/+^ and Npc1^-/-^ MEFs. **C** Intracellular cholesterol (GFP-D4H) staining in Npc1^-/-^ MEFs overexpressing mCherry or the V-ATPase inhibitor SidK-mCherry. Quantification of the normalized mean GFP-D4H fluorescence intensity per cell. **D** Cartoon representation of the V-ATPase. The subunits depleted using siRNA are highlighted and labelled. **E** NPC1^I1061T^ HEK293T cells treated with the indicated siRNA and stained with cresyl violet (1 µM, 96 h after siRNA transfection) to detect and evaluate acidic lysosomes. Cells are outlined in white. Quantification of the mean cresyl violet fluorescence intensity per cell. One-way ANOVA with Holm-Sidak’s multiple comparisons test. **A-C, E** Images are representative of at least three independent experiments. Scale bars: 10 µm and 1 µm (insets). **A**, **C**, **E** Each data point represents the mean of one independent experiment; bars show mean ± SEM, with **A** 16 to 21 cells, **C** 5 to 20 cells, **E** 8 to 30 cells per condition analyzed in each experiment. **A**, **C** Two-sided paired t-test.

**Supplementary figure 7:**
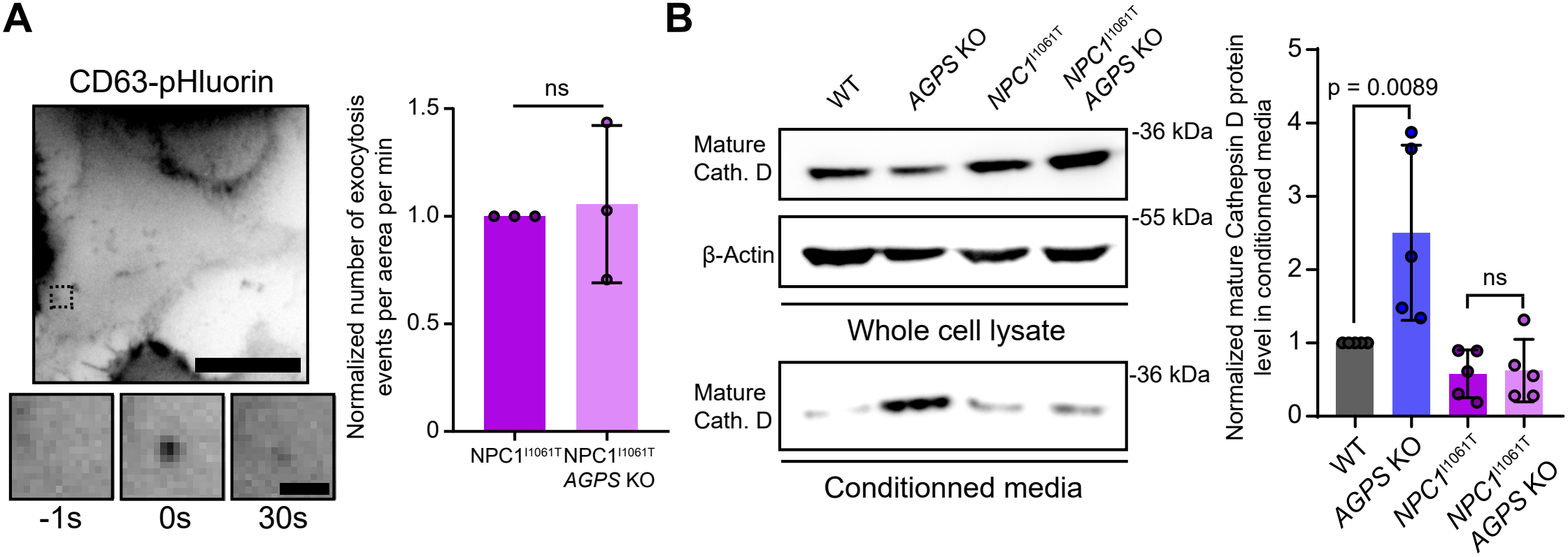
Ether lipid deficiency does not promote lysosomal exocytosis in NPC cells. **A** The exocytosis of CD63-positive endo-lysosomes was quantified using TIRF microscopy on NPC1^I1061T^ and NPC1^I1061T^ *AGPS* KO HEK293T cells overexpressing CD63-pHluorin. ns = not significant. **B** The abundance of mature cathepsin D was monitored by western blot using an anti-cathepsin D antibody in whole-cell lysates and in the conditioned media of indicated cells. The graph shows the quantification of mature cathepsin D level, normalized to that of WT cells, in the conditioned media of indicated cells. **A-B** Data are representative of at least three independent experiments. **A** Scale bar: 10 µm and 1 µm (inset). **A-B** Each data point represents the mean of one independent experiment; bars show mean ± SEM, with **A** 19 to 31 cells per condition analyzed in each experiment. **A** Two-sided paired t-test. **B** One-way ANOVA with Holm-Sidak’s multiple comparisons test.

